# Unseen shagreen: Quantifying an emerging online trade in endangered stingray leather

**DOI:** 10.64898/2026.12.17.775031

**Authors:** Inge M. Turk, Alec B.M. Moore

## Abstract

Understanding the trade of emerging wildlife products is the first step towards sustainable management. One example is the leather or shagreen of stingrays (Dasyatidae), which are not currently CITES-listed despite over half (57%) of species being threatened on the IUCN *Red List*. To address this concern, we characterised supply and commercial interest, and quantified online sales. Since implementing family-level reporting, Indonesia was responsible for 85% of FAO global annual stingray landings (2005-2024). During this period, shagreen-related patent filings and publications increased, alongside a recent (2022-2024) increase in trade of other highly threatened CITES-listed rays (e.g. *Glaucostegus*). Systematic searches of e-commerce platforms provided a first insight into online markets, revealing a minimum of 1248 (observed) and up to 5742 (‘available’) hides for sale, worth US$8-433, with 99% being stingray derived. Stingrays used for leather had estimated disk widths of 21-178cm and included the genera *Himantura, Maculabatis, Pateobatis* and *Urogymnus*. Leather from Endangered and morphologically distinct species, such as *Pateobatis jenkinsii* (Jenkins whipray), and larger hides, were more valuable. Most sellers and hides were on just two e-commerce platforms, and most hides were advertised by sellers based in China (53.85%). For hides with a stated geographical origin (39.1%), over 90% listed Asia, particularly Southeast Asia. Collectively, our results provide evidence of a global and increasing trade in a “luxury/exotic” wildlife product derived from threatened elasmobranchs warranting urgent policy consideration, including possible listing of stingrays on CITES.

## 1 INTRODUCTION

The exploitation of wild organisms is a leading cause of global biodiversity loss and has already been associated with over 500 species extinctions (Hinsley et al., 2023; Maxwell et al., 2016). Demands for food, fashion, jewellery, traditional medicine and exotic pets drives wildlife trade across the tree of life (Andersson et al., 2021; Fukushima et al., 2020; Scheffers et al., 2019). While research has generally focused on high-profile species and illegal trade, legally traded wildlife products can still be unsustainable (Hughes, 2021). Many taxa that are likely threatened with extinction are not protected under international trade regulations such as The Convention on International Trade in Endangered Species of Wild Fauna and Flora (CITES), and therefore lack baseline trade data (Challender et al., 2023; Marshall et al., 2020).

The annual legal trade of wild caught animals is reported to be worth around US$220 billion, and is increasing in demand (Andersson et al., 2021). While the factors that drive trade are complex and not fully understood, one potential component is increased internet usage (Milner-Gulland, 2018). Wildlife products have been exposed to greater audiences through social media, and online marketplaces allow sellers to easily advertise their products while retaining some anonymity (Hinsley et al., 2016; Milner-Gulland, 2018; Salas-Picazo et al., 2023). There is no universal solution to wildlife trade, making assessment and enforcement challenging as each region and species requires specific tactics (Fukushima et al., 2021). The first step to combating trade is identifying new products, and characterising what species are involved in trade. This, in itself, is challenging. Online surveys have been conducted in addition or as an alternative to traditional physical market surveys to obtain easily accessible and inexpensive information about trade (e.g. Chakraborty et al., 2025; Klangnurak et al., 2026; Pytka et al., 2023; Sardari et al., 2022; Siriwat & Nijiman, 2018; Sung et al., 2021). Furthermore, trends in patent filings have been used to identify trends in wildlife product commercialisation (Hinsley et al., 2024).

### 1.1 Sharks, rays and their threats

Over one third of sharks and rays (elasmobranchs) are threatened with extinction, primarily due to overexploitation (Dulvy et al., 2021). Elasmobranchs are harvested for their fins, meat, skins, liver oil, jaws, cartilage and other derivatives (Chakraborty et al., 2025; Dent & Clarke, 2015; Haque & Spaet, 2021; Tyabji et al., 2025). Due to the large value and volumes of trade, research has typically been focused on the fin and meat industries (Dent & Clarke, 2015). However, overlooking the trade of non-fin and non-meat products that potentially intensify exploitation could lead to unforeseen population declines (Dent & Clarke, 2015; Klangnurak et al., 2026).

Stingrays (Myliobatiformes: Dasyatidae) are a species-rich and cosmopolitan group of mostly inshore demersal rays ranging from 22cm to 260cm disk width (DW) (Last et al., 2016a). Some species occupy freshwater systems (e.g. some *Fontitrygon* spp., *Fluvitrygon* spp., *Urogymnus polylepis*), but most occur in marine and estuarine waters (Last et al., 2016b). Multiple cryptic species complexes within the family make identifying species challenging; some species have only recently been described, and further taxonomic issues persist (Borsa et al., 2018; 2026; Furumitsu & Yamaguchi, 2026; Last et al., 2016a; 2016b; 2023; Lim et al., 2015). Stingrays have similar body plans to other myliobatiform rays, such as neotropical stingrays (Potamotrygonidae), round rays (Urotrygonidae) and stingarees (Urolophidae), but differ as they generally possess long, often whip-like, tails which lack caudal fins and lateral skin folds (Last et al., 2016b). While stingrays are found globally, biodiversity is highest in the Indo-West Pacific (Last et al., 2016b).

Stingrays play key ecosystem roles as bioturbators through the physical disturbance of sediment during foraging, shaping benthic communities (D’Andrea et al., 2002; O’Shea et al., 2012; VanBlaricom, 1982). Stingrays also act as secondary to tertiary consumers, regulating prey species while acting as prey for larger elasmobranchs (Flowers, 2021). However, research gaps still exist surrounding the ecological roles stingrays play and, therefore, the consequences of population declines are unknown (Flowers, 2021). Ninety-three species are currently recognised by the International Union for Conservation of Nature (IUCN) Red List of Threatened Species, of which 57% are threatened with extinction (Critically Endangered, Endangered, or Vulnerable; Figure 1).

**Figure 1:**
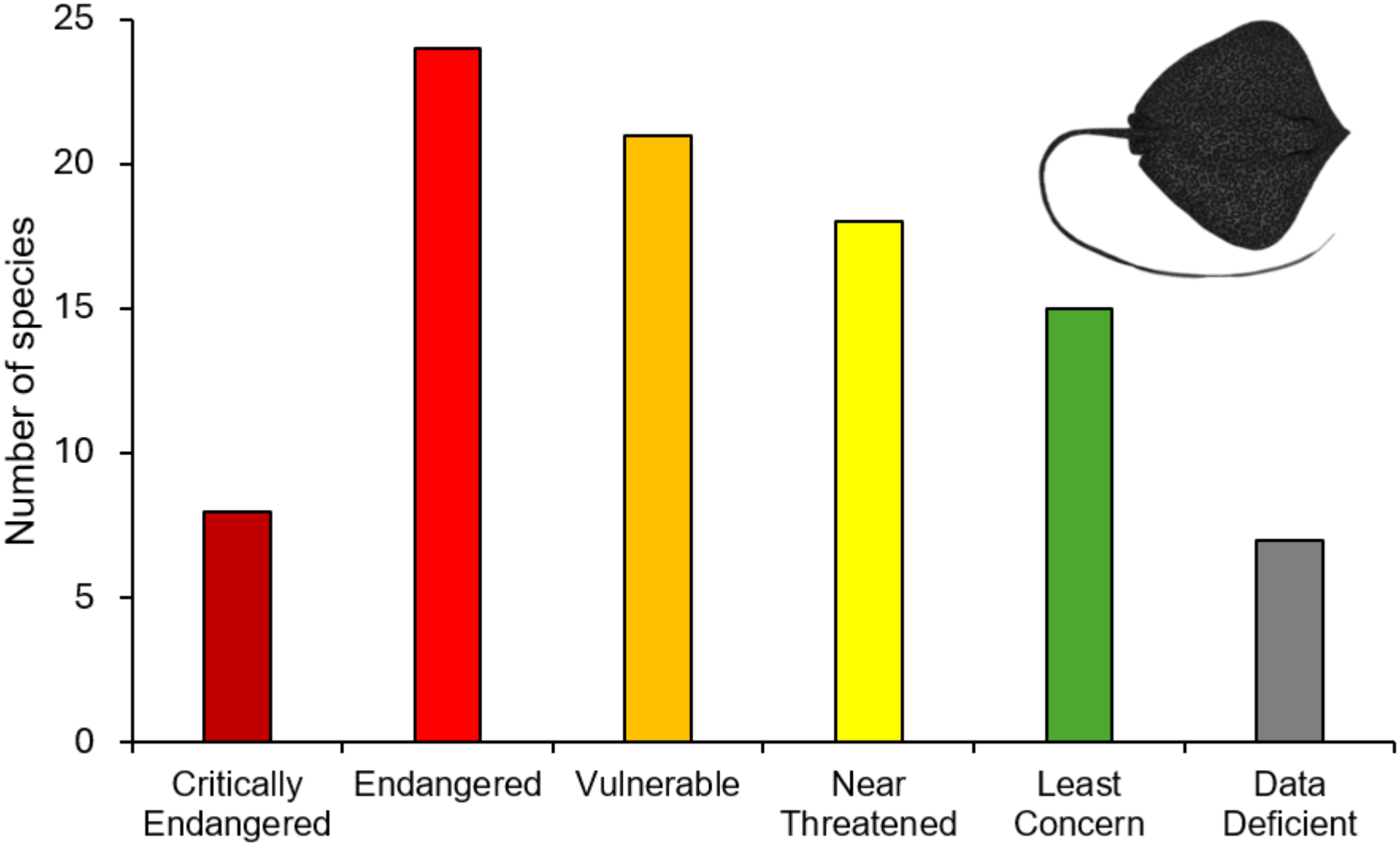
IUCN Red List of Threatened Species threat categories for the family Dasyatidae (stingrays). Data from IUCN (2025).

### 1.2 Stingray leather

Elasmobranch skins have been turned into leather, known as shagreen, for centuries, across a variety of cultures and uses (Guth, 2015). The skins of elasmobranchs are covered in dermal denticles, which vary across taxa. Some stingray species, mainly from the genera *Brevitrygon*, *Fluvitrygon*, *Fontitrygon*, *Himantura*, *Maculabatis*, *Pastinachus*, *Pateobatis* and *Urogymnus*, have a dense band of granular secondary dermal denticles along the centre of their dorsal surface called a denticle band, that varies in width and shape with both species and size (Last et al., 2016a; 2016b; Figure 2A). Stingray leather is derived from these skinned and processed denticle bands (Figure 2).

**Figure 2:**
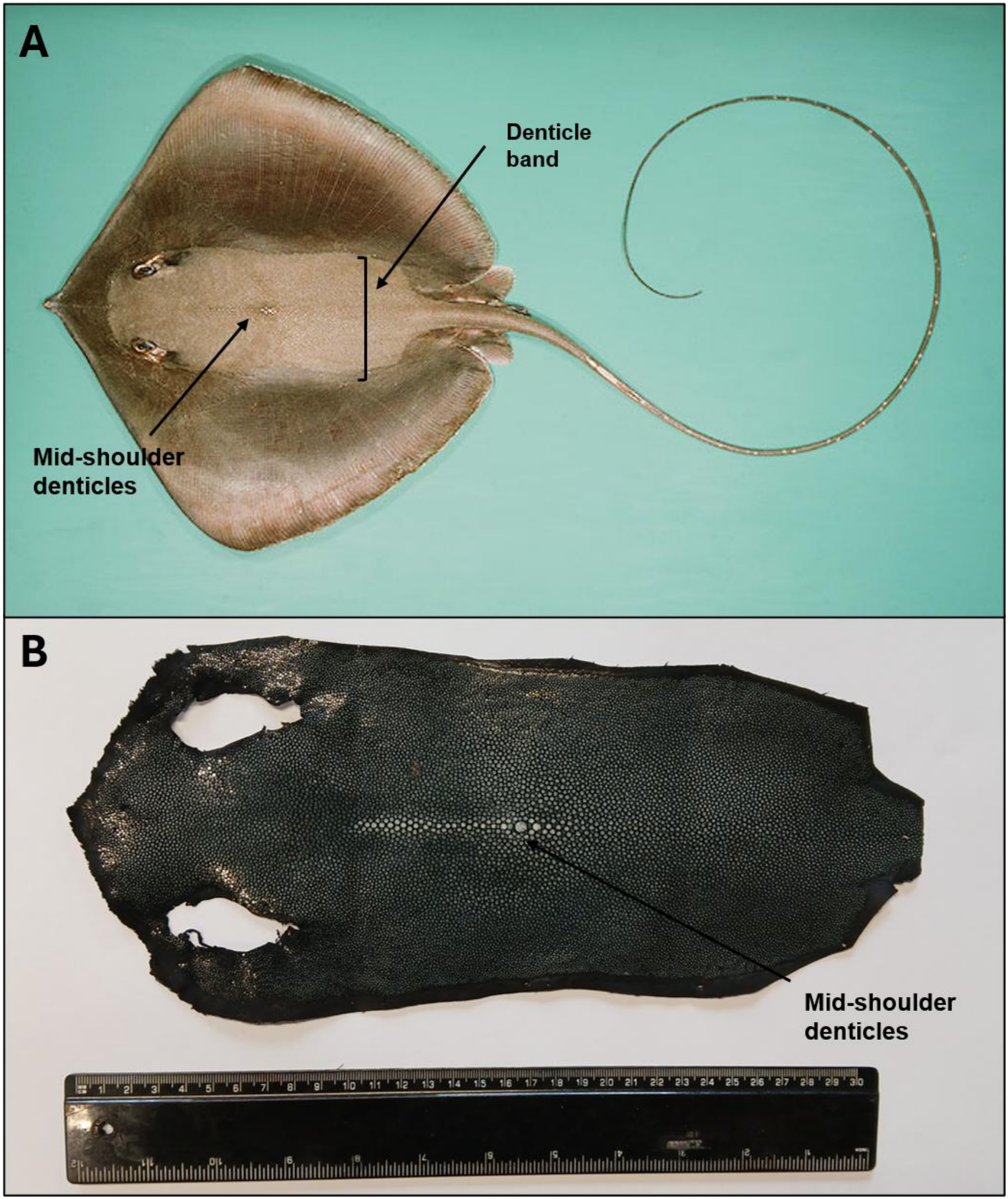
A) *Maculabatis gerrardi* credit: <u>J. E. Randall (1980)</u>, CC-BY-NC-4.0; B) polished stingray leather hide, Dasyatidae unidentified type.

Current literature about stingray-derived leather is limited to industry papers, mentions in the biological literature, and/or publications over 20 years old (e.g. Karthikeyan et al., 2009; Sahubawa et al., 2018; Sahubawa & Pertiwiningrum 2020, Clark-Shen et al., 2021; Dent & Clarke, 2015; Haque et al., 2018; Haque & Spaet, 2021; Tyabji et al., 2022, Grey et al., 2006; Pauly et al., 2005), leaving only patchy information surrounding the value, consumer preferences, genera and regions involved. Concerningly, the trade of ray skins appears to be occurring globally with increasing demand (Clark-Shen et al., 2021; D’Alberto et al., 2022; Dent & Clarke, 2015; Pauly et al., 2005; Muttaqin et al., 2024), but unlike other rays, such as sawfishes (Pristidae), wedgefishes (Rhinidae), giant guitarfishes (Glaucostegidae), guitarfishes (Rhinobatidae), devil rays (Mobulidae) and neotropical rays (Potamotrygonidae), dasyatids are not listed under CITES Appendix I or II and, therefore, the trade of these species is not internationally restricted or regulated.

### 1.3 Project aims

To provide insights into an otherwise under-documented trade of stingrays for their leather, we used a multi-faceted approach to evaluate trends in demand and the current state of trade. Here, trends in stingray landings, CITES-listed batoid skin trades, patent filings and publications are reviewed to explore existing reports of increasing demand for ray leather. Expanding on the guidance provided by Stringham et al. (2021), a systematic online search methodology was developed to: i) quantify the value and magnitude of trade on e-commerce platforms, ii) determine the composition of trade by identifying species and leather types involved, iii) identify regions involved, and the potential roles they play, and iv) investigate what other wildlife products are associated with trade.

## 2 METHODS

### 2.1 Ethics statement

This methodology was approved by the [anonymised for peer review, will be added upon acceptance] University Ethics Committee (ref: 1480). Systematic searches of e-commerce platforms were done manually, without the use of a web scraper. Only publicly available data was collected. Sellers were not contacted and no private groups were accessed. Data collection was minimised during the planning stage to only collect information relevant to the research questions (Morcatty et al., 2024). All personally identifiable information collected such as usernames, shop names, URLs and listing numbers were encrypted and stored offline, and subsequently anonymised and deleted post-collection. Location data was limited to the country level. Platforms with small quantities of relevant listings are anonymised to prevent reidentification.

### 2.2 Trends in demand

To examine trends in landings, the Food and Agriculture Organisation (FAO) Fisheries and Aquaculture “global production by production source 1950-2024” dataset was obtained using FishStatJ (FAO, 2026). Aquatic Sciences and Fisheries Information System (ASFIS) species categories were selected to reflect stingray and overall ray (Superorder Batoidea) landings (Figure S1). Direct records of stingray skin and leather are not included in this database, as it only reports consumable products. Country-level data was averaged between 2000 and 2024, only including years where countries reported trade, as years with zero landings may have been reported above the family level.

CITES trade data is available from UNEP-WCMC (2026). Comparative tabulation data was used to select batoid skin-related records (Figure S2). Potential re-export data, represented by differing origin and export countries, was removed (Foster et al., 2016). Where the import and export quantities varied, the lowest count was taken. Rows that did not contain units were classed as quantity (CITES Secretariat and UNEP-WCMC, 2022).

A manual search of Google Patents was conducted in August 2026 using the search terms “stingray AND leather(s)”, “stingray AND skin(s)”, “ray AND leather(s)”, “ray AND skin(s)”, “shagreen”, “galuchat”, and “rayskin(s)”. Patents were grouped into two categories: i) “direct” – those which were directly applicable to stingray leather and ii) “indirect” – patents which mentioned their potential applicability for stingray leather. Patents which used the term “shagreen” but did not specify which specific elasmobranchs their technique or product applied to were included.

Literature searches related to stingray leather were conducted on Google Scholar and Web of Science in March and August 2026. Literature was included if it mentioned stingray leather (or related terms) in the abstract, and if it was related to the commercialisation of stingray leather (e.g. processing/marketing). Literature related to history, medical applications and conservation were excluded. Author country, year published and type of publication (e.g. industry paper) were recorded.

### 2.3 Identifying stingray leather

Taxonomic sources, species descriptions and various identification guides were reviewed to ensure that other elasmobranch leathers were not mis-identified as stingray (e.g. Ebert et al., 2021; Jabado, 2019; Last et al., 2008; 2010; 2016a; 2016b; White et al., 2006; 2018). After reviewing descriptions of other families, it was determined that the denticle bands and squamation patterns seen in stingrays were distinct due to their density, size and shape. Most hides were only able to be identified to the family level, as after being removed from the animal, processed, tanned and worked, they lack most morphological characteristics normally used to determine species and genus. For hides with some defining characteristics, species were identified following the descriptions in Table S1. Some artificial stingray leather and shagreen products are available; however, these differ to those from genuine leathers due to their very regular patterning. Artificial shagreen is often advertised in large rectangular sheets, which are not cut into the shape of real hides, do not have cutouts where the spiracle/eye region used to be, and sometimes have multiple sections of mid-shoulder thorns on one piece of leather. For the present study, only full stingray hides were recorded to reduce the possibility of including artificial products.

### 2.4 Pilot study

A pilot study was conducted to assess the scale of stingray leather trade, and which online platforms and search terms would be most effective during systematic searches (Stringham et al., 2021). A list of potential search terms was identified by combining terms such as “ray”, “stingray”, and “shark” with “leather”, “pelt”, “hide” and “skin”. Other terms known to describe elasmobranch skins were included: “shagreen” and “galuchat”. Searches conducted on multiple search engines led to a list of effective search terms and platforms to be used in systematic searches (Table 1). Platforms were selected by their popularity and quantity of stingray leather available for sale. Due to time constraints, searches were restricted to English-based e-commerce platforms which facilitate multiple independent sellers on their sites.

**Table 1:**
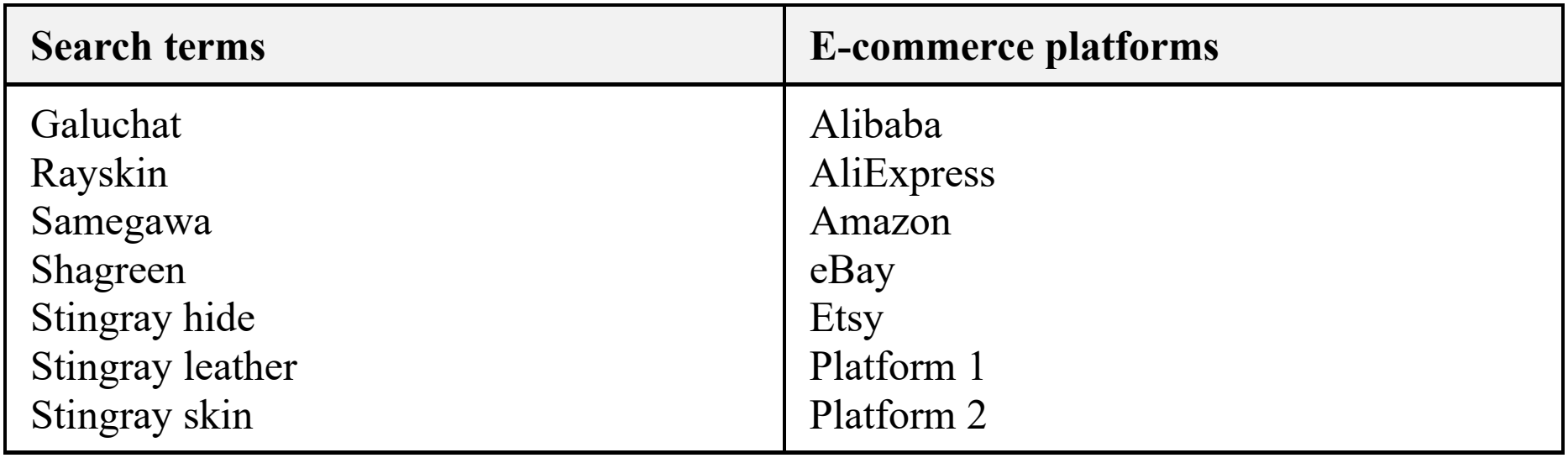
List of search terms and e-commerce platforms selected for systematic searches. Two platforms are anonymised due to low numbers of stingray leather listings (see Ethics statement).

### 2.5 Systematic search protocol

An exhaustive and systematic search protocol was developed using the search terms and platforms identified in the pilot study (Figure 3). After searching for a search term within a platform, a list of URLs and images of listings of stingray hides were collected. Shops of sellers that advertised hides were explored for further stingray hides. Other wildlife products advertised by sellers were also noted. In cases where sellers advertised over 1000 listings, seller items were scrolled through until evidence of additional listings of wildlife products were found, and searches were conducted within seller shops to identify additional stingray hides. URLs from suggested listings of stingray hides were also collected to ensure all hides were recorded; however, the majority of these were also included within the searches or seller shops. The following measures were taken to avoid duplication: i) reverse image searches were applied to images from listings, ii) listings that contained the same image(s) were grouped to ensure each hide was only counted once, iii) sellers were considered the same seller if usernames or shop names were similar (e.g. StingrayLeatherSeller, stingrayleatherseller and Stingray Leather Seller), iv) sellers which listed the same items with the same images and originated from the same country were considered the same seller, v) hides listed with a brand name were only recorded from the brand’s own shop. Sold listings were not included in searches, but listings that were sold between the collection of URLs and data collection were included.

**Figure 3:**
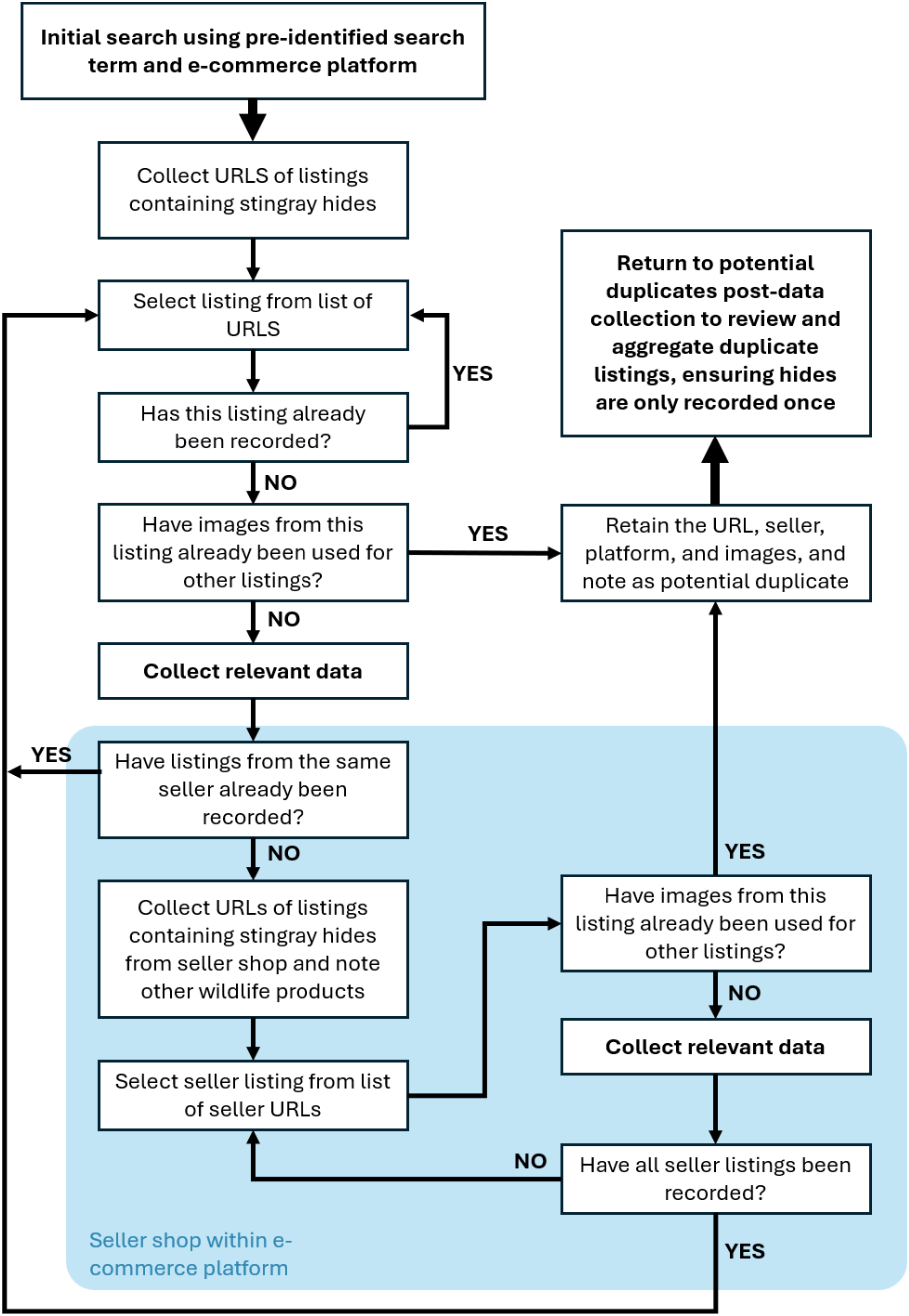
Iterative online search protocol developed to exhaustively search e-commerce platforms for stingray hides using pre-identified search terms.

### 2.6 Data collection and analysis

Searches and data collection were conducted over ∼1 month in June and July 2026 with a total effort of 82 hours. Hides were given an identification number, and URLs, images and platform item numbers were retained for cross-referencing. The number of hides which were present in images were recorded as a minimum count. The total number of hides listed as available for sale was also recorded. In cases where over 500 hides were listed for sale, the number of available hides was recorded as either the number of hides visible in images or, when no images match the description, a minimum count of one.

The price, size, seller country, origin location, hide type (raw, unpolished, polished), hide taxa and size was recorded. Where possible the first available listing date was recorded. Some platforms (e.g. Etsy) update their listing date after each sale, leaving dates to not be representative of when the item was first listed for sale. The width of hides was recorded at the widest point and the length from the top to the start of the tail section, except for *P. jenkinsii* type hides, which were measured until the end of the hide (Figure S3). Measurements only included sections of leather with dermal denticles present. Hide area was estimated by multiplying the width by length. Approximate DWs were calculated using denticle band widths described in literature (Table S2). Prices were converted to US$, and where multiple prices were available, the lowest was recorded. Data analyses and visualisation were conducted using Microsoft Excel and R version 4.5.3 (R Core Team, 2026).

## 3 RESULTS

### 3.1 Landings

FAO productions data shows a sharp increase in dasyatid landings after 2004. Since Indonesia started reporting stingray landings to the family level, it has remained by far the largest reporter of stingray landings, reporting an average weight of 32,094 tonnes yearly (85% of landings from 2005-2024; Figure 4). For reported years between 2000 and 2024, Japan was the second largest reporter of stingray landings, reporting 4886 tonnes yearly until 2006, when dasyatids were recorded into a coarser category. Other countries which reported >500 tonnes of stingray landings per recorded year included Mexico, Venezuela and Côte d’Ivoire (Figure 4). Within batoids, stingrays contributed the second greatest weight of landings, behind Rajidae, contributing 31,063 and 48,042 tonnes per year between 2000 and 2024, respectively (Figure S4B). Batoid landings increased between 1950 and 2003, before decreasing, contrasting trends in dasyatid landings (Figure S4A). Most landings were not reported to the family level and were, instead, encompassed in the “rays, stingrays and mantas NEI”, where “NEI” means “not elsewhere included” (Figure S4B).

**Figure 4:**
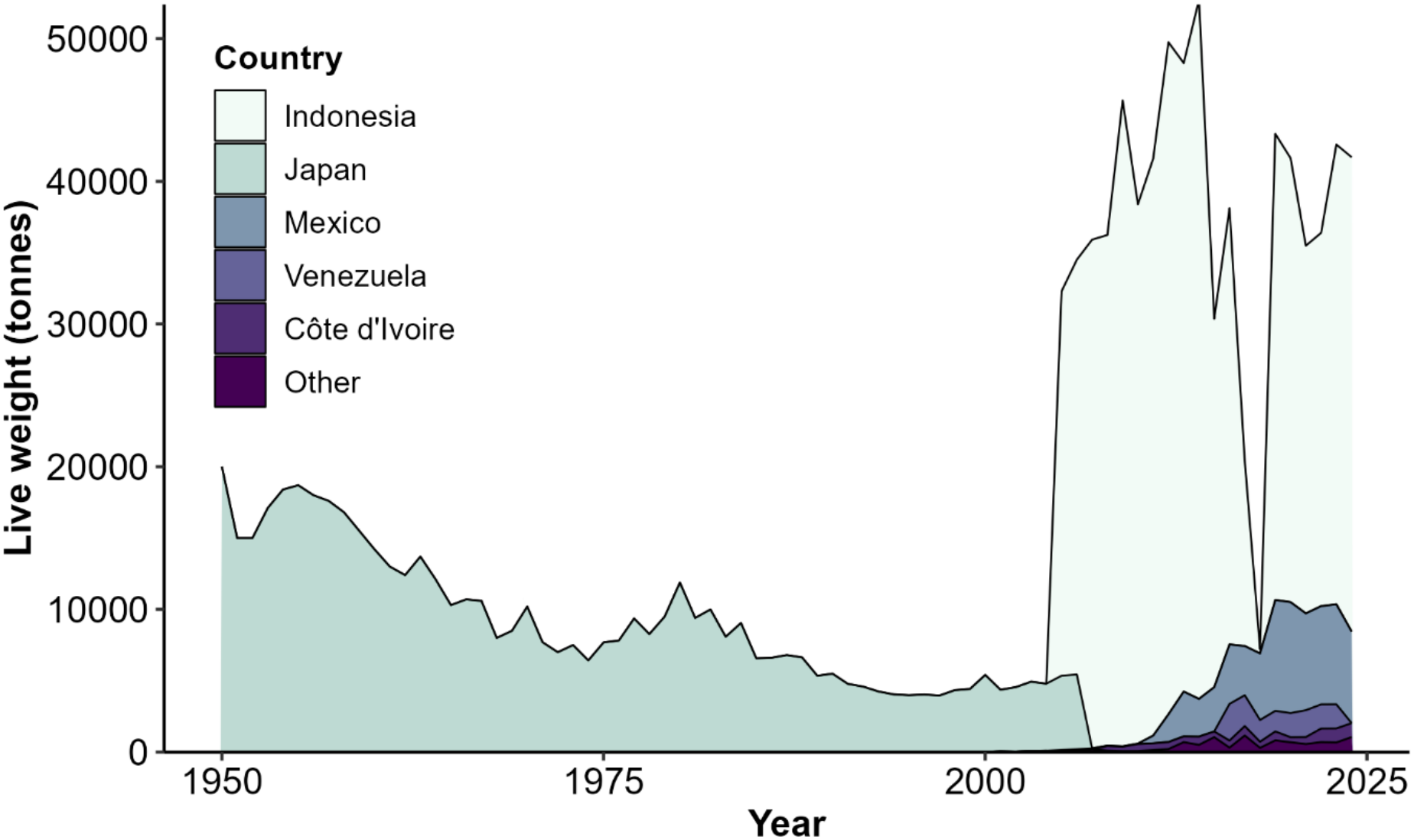
Reported live weight of Dasyatidae landings from 1950-2024 in tonnes. The top five reporting countries between 2000-2024 are highlighted. Data from FAO (2026).

### 3.2 CITES-listed ray skin trade

CITES trade data revealed skin and leather trade representing 5 families: neotropical stingrays, devil rays, giant guitarfishes, wedgefishes and guitarfishes. By weight, *Glaucostegus* (giant guitarfishes) and *Rhynchobatus* (wedgefishes) contributed the greatest amount of trade between 2020 and 2024, with a broadly increasing trend over this period. Some minor trade of *Mobula* (devil rays) was also recorded (Figure 5), along with 0.01kg of skins of *Rhina ancylostoma* (bowmouth guitarfish). Indonesia was the largest exporter of leather from CITES-listed rays comprising up to 97.6% and 95.9% of *Glaucostegus* and *Rhynchobatus* exports. *Glaucostegus* and *Rhynchobatus* skins were also exported from Yemen and Sri Lanka. All *Mobula* exports were from Sri Lanka. Ray skins were overwhelmingly imported into Hong Kong, accounting for 89.9%, 87.7% and 100% of *Glaucostegus, Rhynchobatus* and *Mobula* imports. Thailand accounted for the rest of *Rhynchobatus* imports (12.3%) and other importers of *Glaucostegus* included Vietnam (5.8%), Thailand (4.0%), China (0.38%) and the United Kingdom (<0.01%).

**Figure 5:**
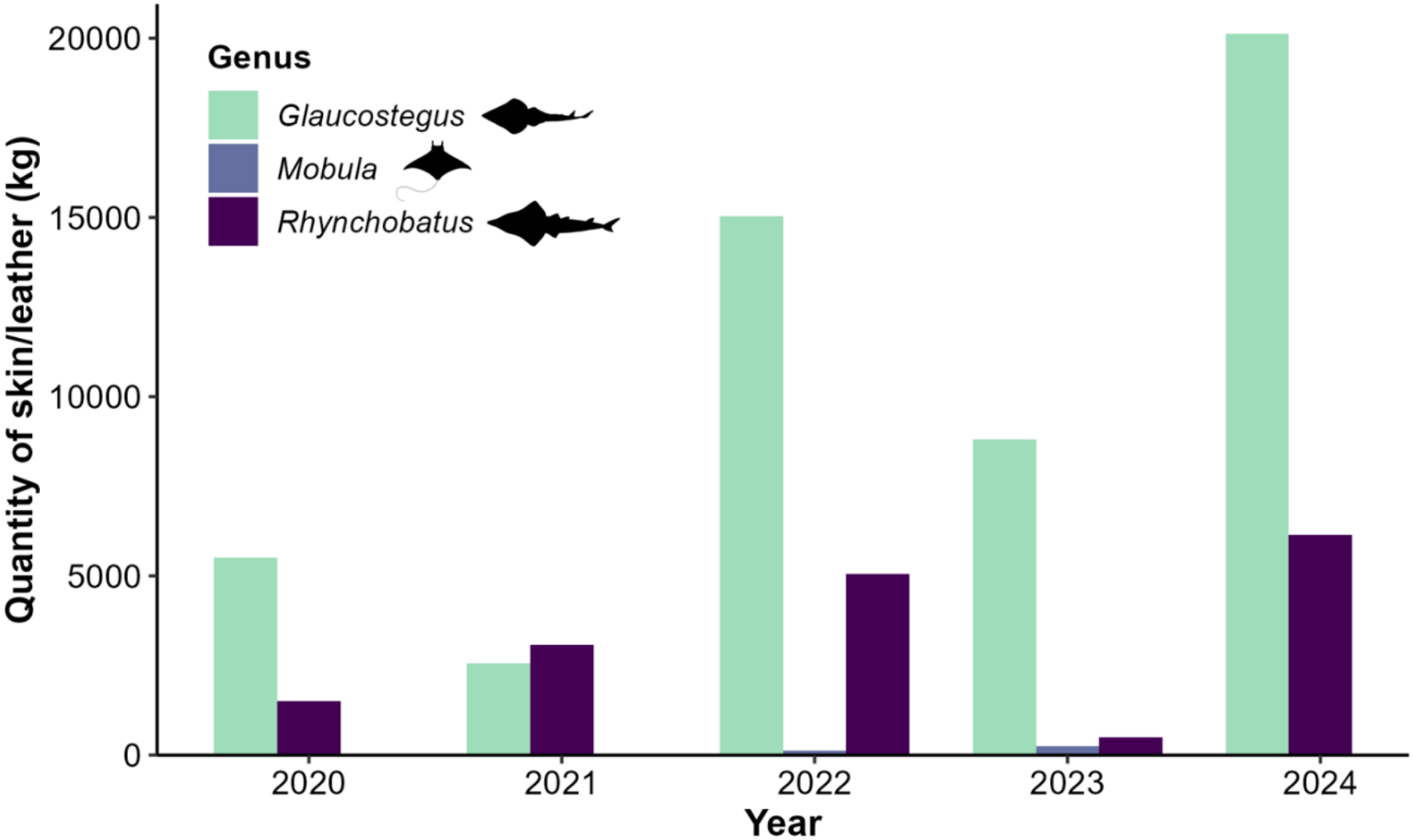
Weight (kg) of skins and leather traded of CITES-listed batoids. Trades of *Rhina ancylostoma* (bowmouth guitarfish) were excluded due to their low quantity of trade: 0.01kg in 2021. Data from UNEP-WCMC (2026).

Since becoming CITES listed, additional trade reported without weight comprised overwhelmingly of *Rhynchobatus* and *Glaucostegus*, comprising 5468 and 3489 skins respectively. Trade in *Mobula* consisted 4 “leather products (small)” and 55 “skin pieces”. Reported trade of *Potamotrygon* and *Pseudobatos* limited to 2 “leather products (small)” and 45 “skin pieces”.

### 3.3 Interest in stingray leather

A total of 39 patents were identified as directly relating to either the processing of stingray leather or items specifically using stingray leather, filed between 1921 and 2022 (Figure 6A). Multiple patents were filed in Thailand (n=9), the United States (n=8), France (n=5), Japan (n=5), China (n=2) and Russia (n=2), and one patent was filed in each of the following: Australia, Austria, Germany, South Korea, the Soviet Union, the United Kingdom and with the European Patent Office. An additional 30 patents did not describe stingray leather as the main material in their product or process but mentioned that the patent also applied to other leathers or skins including that of stingrays (“indirect” patents). Over 75% of patents were filed after 2000. Twenty-four dissertations, papers, books and articles (hereon: publications) relating to the commercialisation of stingray leather were found on Google Scholar and Web of Science, published between 2004 and 2025 (Figure 6B). The majority of these were only recorded from Google Scholar (n=19), with five found across both Web of Science and Google Scholar. The number of publications peaked between 2016 and 2020, before dropping slightly over the next five years. The majority of publications (20/24) were written by authors from Indonesia, all of which were related to industry or marketing. Authors based in India contributed two publications and one publication was recorded from Ethiopia and Pakistan.

**Figure 6:**
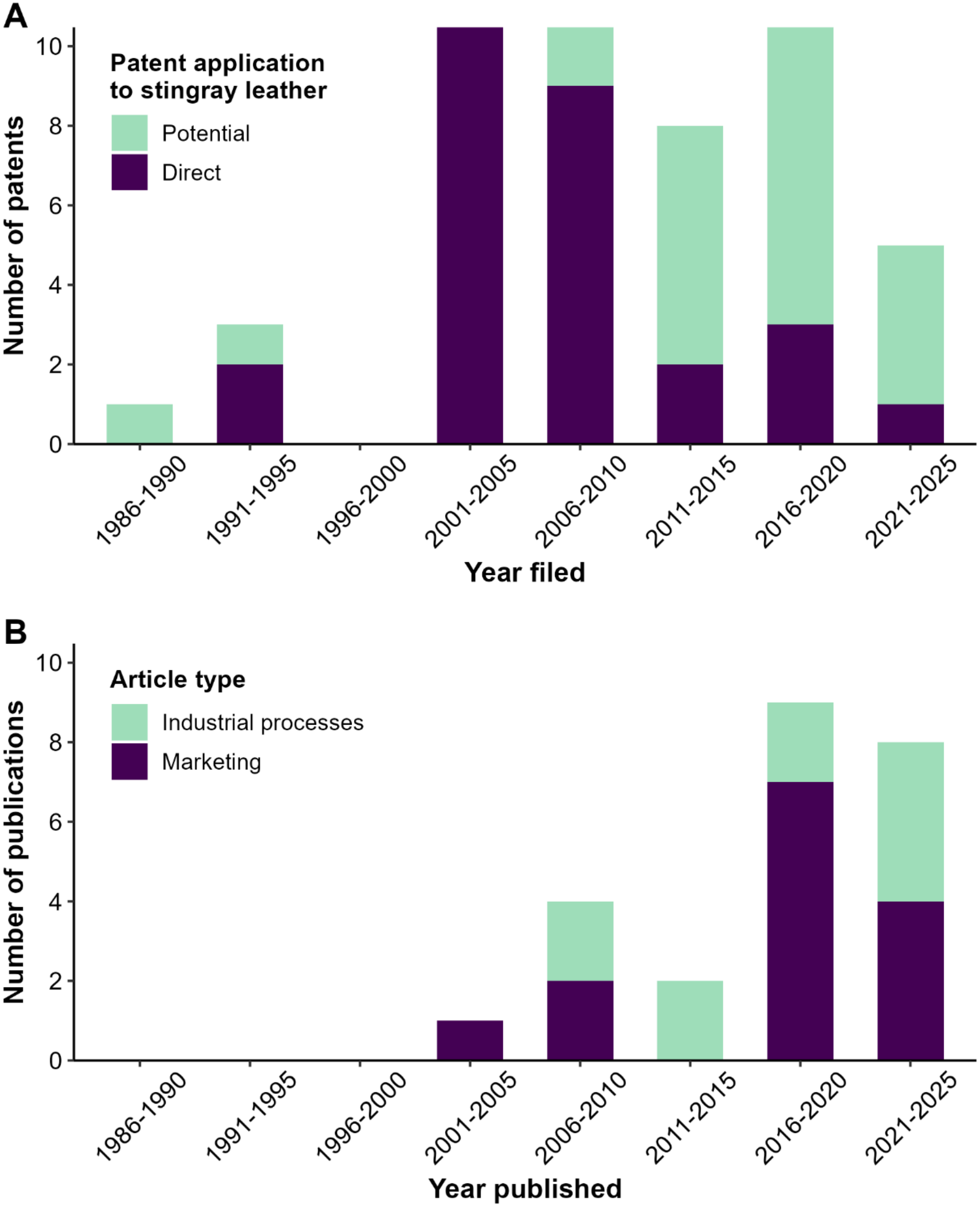
Measures of commercial and industrial interest in stingray leather over the past 50 years. A) Patent filings relating to stingray leather. “Direct” patents include patents that specifically describe the processing of stingray leather or the use of stingray leather in a product. “Indirect” patents include patents that describe processes or the design of a product, in which the patent mentions a potential application to stingray leather. B) Number of publications published per year, categorised by article type.

### 3.4 Quantifying online trade

A total of 1247 stingray hides and one giant guitarfish hide were identified from images across seven e-commerce platforms. 5742 hides were listed as ‘available to buy’ from sellers. Thirty-nine unique sellers were identified. The highest number of sellers were present on eBay (46%), followed by Etsy (33%) (Figure 7A). Six sellers advertised their products across two or more platforms. eBay facilitated the largest number of hides (35%), followed by AliExpress (14%), Etsy (13%), Amazon (6%) and Alibaba (6%) (Figure 7B). An additional 5% of hides were advertised on anonymised platforms (see Methods).

**Figure 7:**
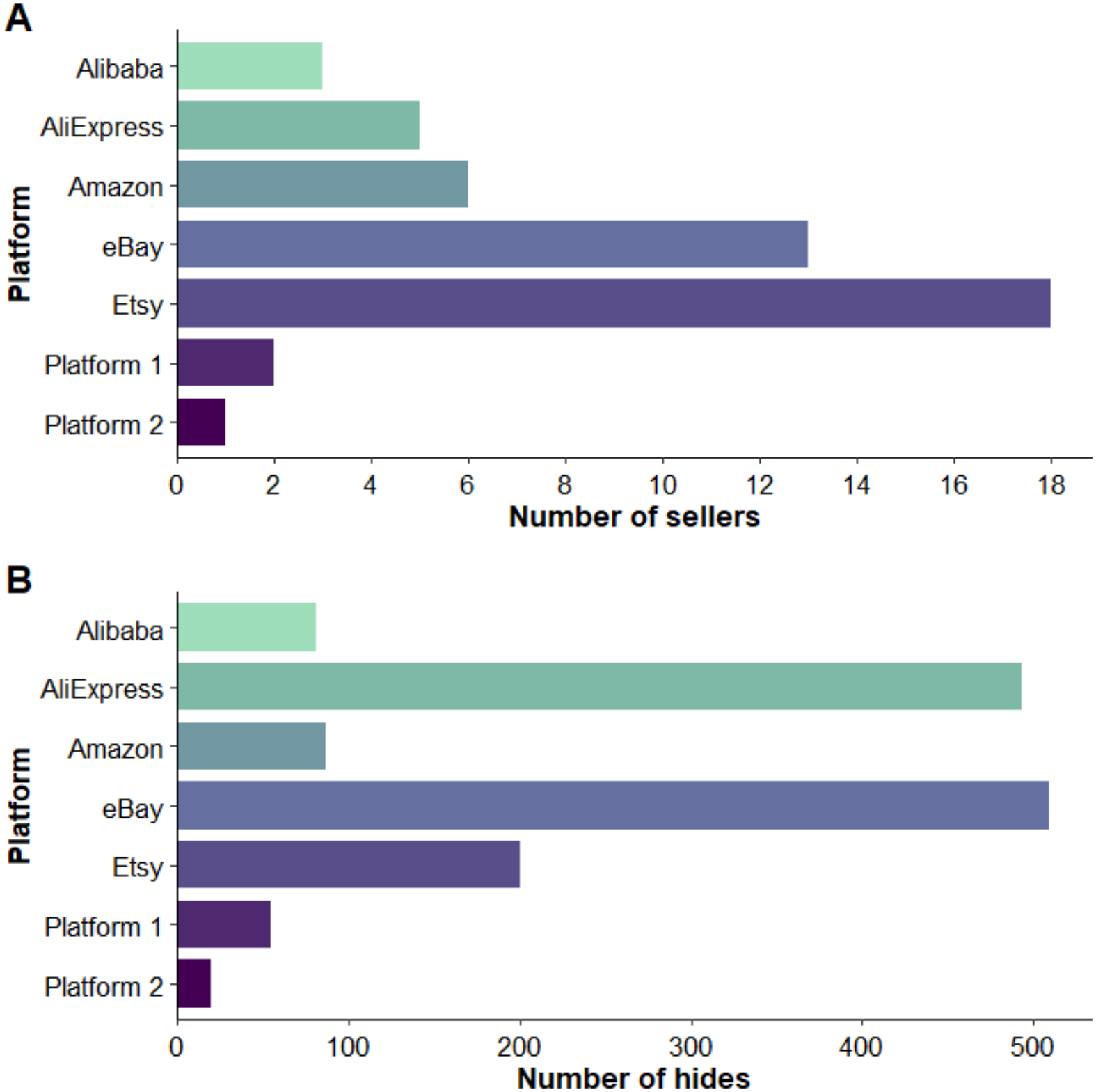
Number of A) sellers and B) hides recorded per platform.

### 3.5 Types of hides

91% of stingray hides could not be identified beyond the family level (Dasyatidae). Of those that could be, 7% were identified as *P. jenkinsii* type, 1.52% as *H. uarnak* complex type, 0.56% as *U. asperrimus* type and 0.08% as *M. gerrardi/macrura* type (see Table S1 for descriptions of hide types). Over half of stingray hides were polished (n=700). A further quarter were unpolished (n=319) with 70% (n=222) of these having a white diamond (Dasyatidae unidentified) or strip (*P. jenkinsii* type) shaped section around the centre thorn(s). An additional 55 hides had miscellaneous artificial patterns including spider webs, tiger print, leopard print, flowers, skulls and shapes. The rest of hides were described as ‘raw’ (n=228, 18%), including all *H. uarnak* complex, *M. gerrardi/macrura* and glaucostegid type hides. *Urogymnus asperrimus* type hides were all polished.

The size of 1020 stingray hides ranged from 5cm to 43cm in width and 20cm to 91cm in length (Figure 8). The estimated DW of the smallest hides ranged from 13-36.5cm (mean = 20.8cm) and 112-314cm (mean = 179.9cm) for the largest hides (Figure 8). The mean estimated DW was 83.2cm.

**Figure 8:**
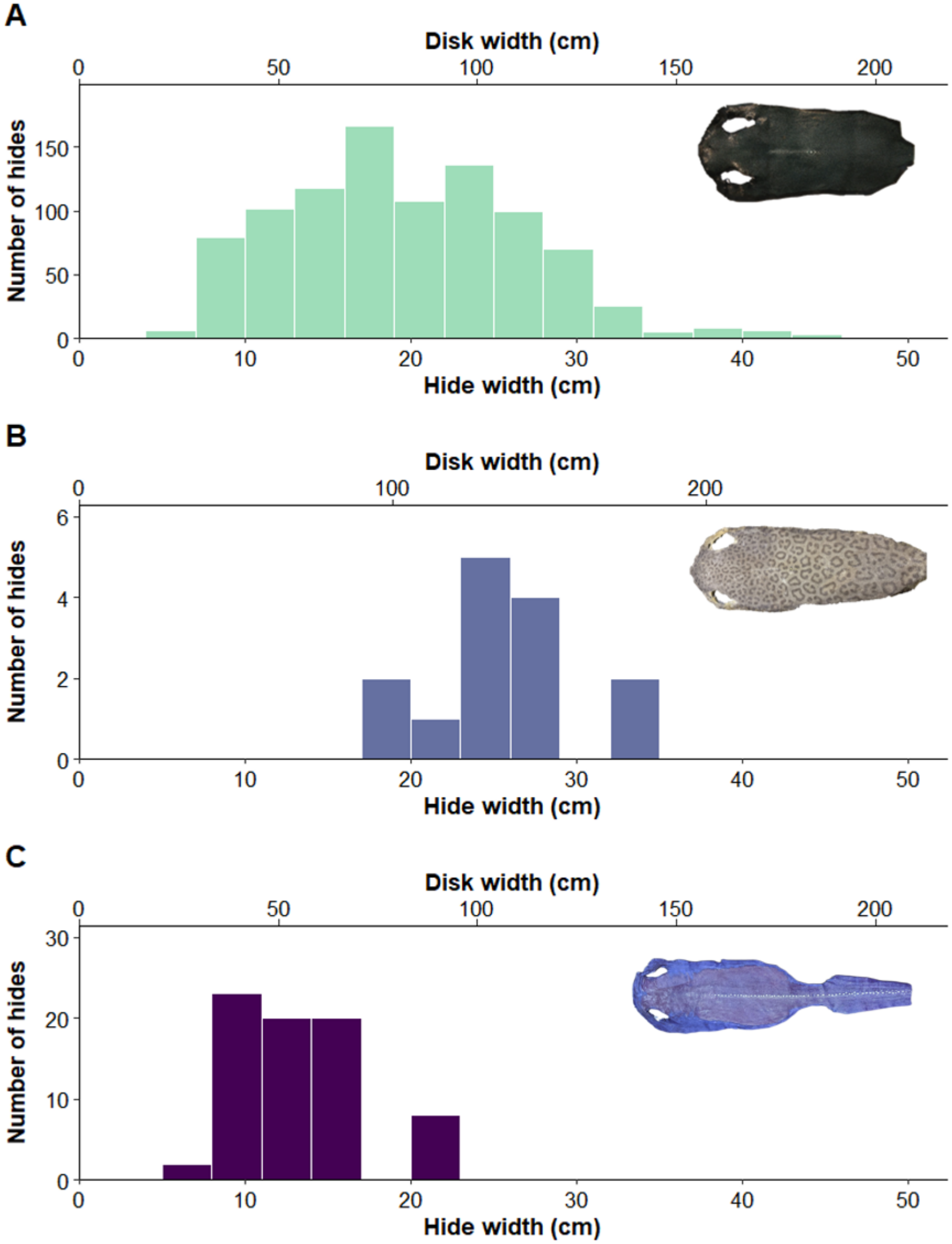
Hide widths and estimated disk widths from A) unidentified Dasyatidae hides, B) *Himantura uarnak* complex type hides, and C*) Pateobatis jenkinsii* type hides.

### 3.6 Geographical trade trends

Most (64.50%) hides were advertised by sellers based in Asia, with Chinese sellers contributing 53.85% (Figure 9). The remainder of sellers were from the United States (14.02%), the United Kingdom (7.05%), Thailand (5.05%), Hong Kong (4.49%), Latvia (4.65%), Indonesia (4.57%), Germany (2.80%), Ukraine (1.92%) and Taiwan (1.60%). The most individual sellers were from the United States (n=16/39), followed by China (n=9/39). All other countries contributed less than five sellers (Figure 9). Origin region was mentioned by sellers for 39.10% of hides. Over 90% of these were listed as originating from Asia. Some were listed as originating from wide regions: “Myanmar to Indonesia” (n=25), “Japan/Southeast Asia” (n=25), Southeast Asia (n=16), and Asia (n=6). Specific origin countries were listed as China (n=141), Indonesia (n=111), Thailand (n=101), Taiwan (n=20) and Japan (n=13). The remainder were advertised as originating from the United States (n=33) or Italy (n=12). Two sellers advertising 1.44% of hides mentioned hides were processed in Italy (n=10) and “Japan/Southeast Asia” (n=8).

**Figure 9:**
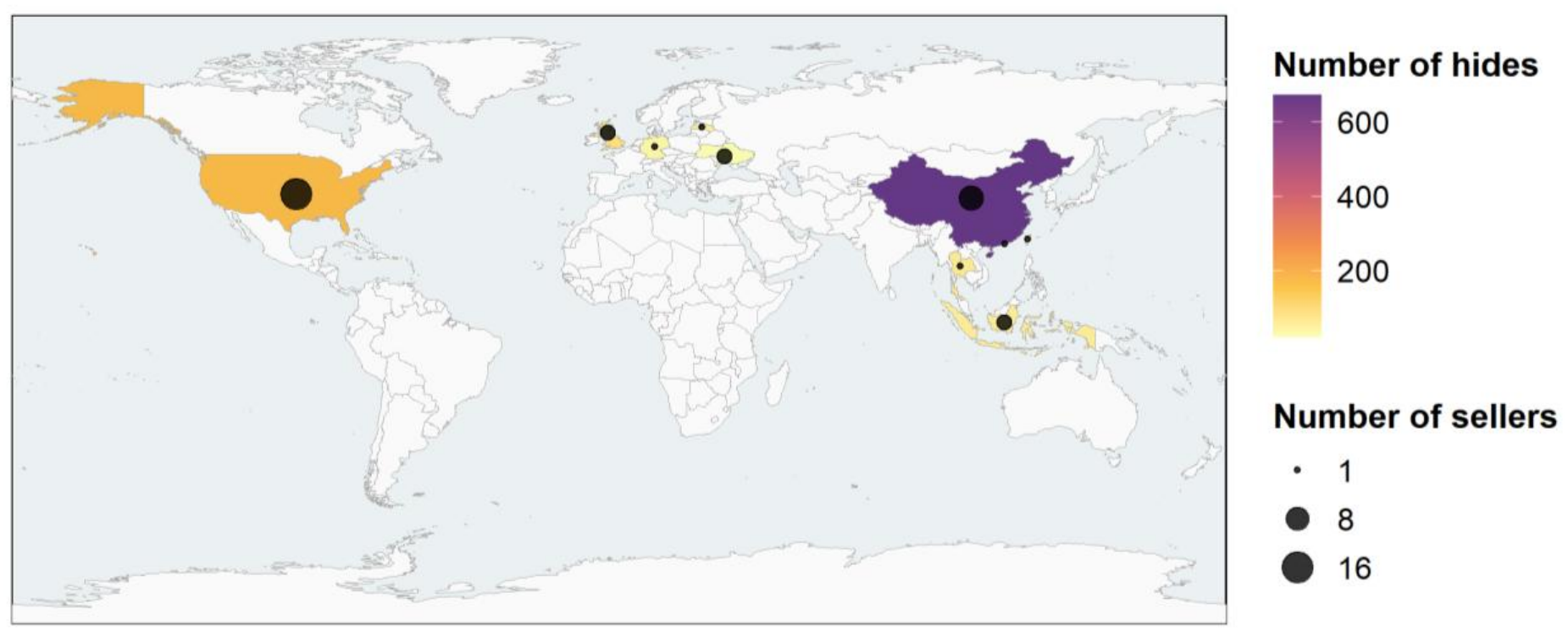
Countries in which sellers advertising stingray leather hides stated they were based in.

### 3.7 Value of hides

Stingray hides were priced from US$8.48 to US$432.56 (mean: US$78.16). For unidentified Dasyatidae hides the median value was US$60.00. Identified hides were valued notably higher. *Pateobatis jenkinsii* type hides had a median price of 108.51US$ (25.71-128.57US$), with *H. uarnak* complex type, *U. asperrimus* type and *M. gerrardi/macrura* type median prices being US$150.00 (US$82.43-290.00), US$275.90 (US$275.90-353.20) and US$68.40, respectively (Figure 10A). T-tests revealed that *P. jenkinsii* hides were priced significantly higher than Dasyatidae unidentified hides (p<0.0001). Dasyatidae unidentified hides with larger areas were significantly more valuable than smaller hides (Figure 10B). Additionally, unpolished hides were significantly less valuable than polished hides (p=0.0006), but the interaction term between size and unpolished hides revealed a significant positive relationship (p<0.0001, Table S3). There was no significant difference between the type of pattern and value of unpolished hides.

**Figure 10:**
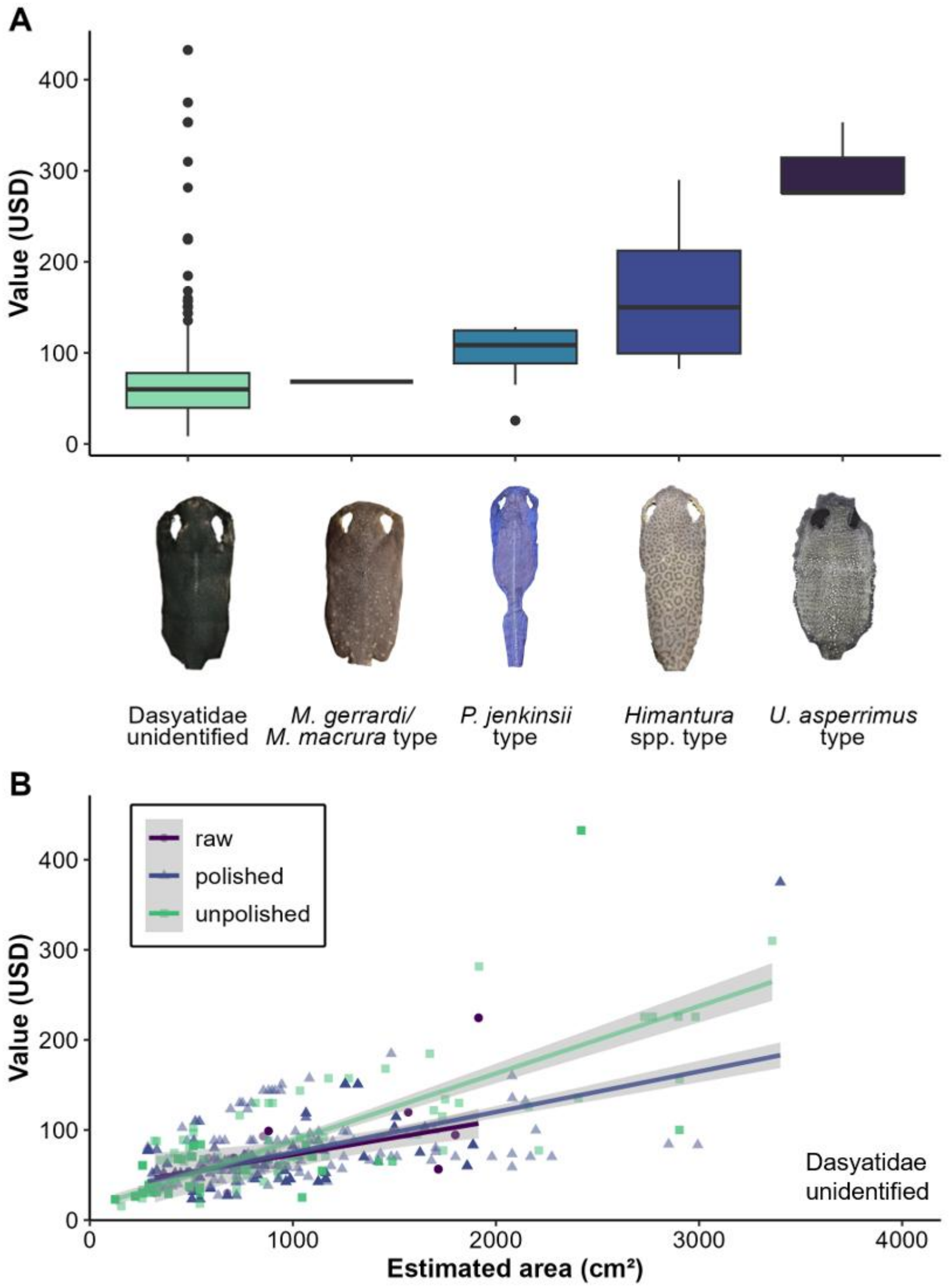
Trends in value (USD) of stingray hides. A) Value of different taxa types identified form online stingray leather listings. B) Value of Dasyatidae unidentified hides with different finishing types and varying estimated area of leather. 95% confidence intervals are shown.

### 3.8 Product descriptions

All *H. uarnak* complex type hides (n=19) were listed as “tigerray”, “tiger shark” or “great leopard stingray”. Thirteen of these were additionally advertised as *Himantura undulata*. All seven *U. asperrimus* type hides were described as “porcupine”. Over three-quarters of *P. jenkinsii* type hides were listed as “male” (n=63). An additional fifteen were advertised as “row stone stingray”, “row stingray”, “spine stingray”, “multispine stingray” or “row diamond leather”; one was advertised as *Himantura jenkinsii*. 8.20% of unidentified Dasyatidae hides were advertised with binomial names, some of which are currently recognised: *Pastinachus sephen* (Cowtail stingray, n=5), *Hypanus americanus* (Southern stingray, n=3) and *Hypanus sabinus* (Atlantic stingray, n=2), others of which may be synonyms: *Dasyatis bleekeri* (n=34, potentially *Pateobatis*), *Himantura gerrardi* (n=29, potentially *Maculabatis*) and *Dasyatis zugei* (n=24, potentially *Telatrygon*). Additional terms and common names used to describe stingray hides are provided in Table S4.

The source of stingrays was mentioned for 3.93% of hides, with 19 listed as farmed and 30 listed as wild-caught. Additionally, some hides were listed as “sustainable”, “eco-friendly” or as “byproducts of the meat industry” (Table S5). CITES or permits were mentioned by 12.82% of sellers, with all mentioning that the species is either not CITES listed, does not require permits or that the seller meets CITES regulations. It should be noted that stingrays are not currently CITES-listed. Over 1000 hides were listed as “authentic” or related terms and nearly 20% were listed as “luxury” or “luxurious”. Over half of sellers advertised their hides as “exotic”, “unique”, “distinctive” or similar terms. Additionally, two sellers mentioned that stingray leather was historically used and five hides were advertised with some relation to Japanese culture (Table S5).

### 3.9 Other wildlife products

Over one third of sellers (n=15/39) sold non-hide stingray leather products including cowboy boots, bags, belts, wallets, watch straps, wall tiles, accessories, katanas/sword handles, picture frames, trays, small sections of leather and partial hides. Seven sellers also sold shark products such as shark leather, including full hides, sections of leather and accessories, shark teeth and shark jaws. Shark jaws were reportedly from *Carcharhinus leucas* (bull shark)*, Isurus oxyrinchus* (shortfin mako shark) and *Prionace glauca* (blue shark) all of which are listed on CITES Appendix II. Over two thirds of sellers (72%) also advertised non-elasmobranch wildlife products such as exotic leathers, furs and thorns from mammals, reptiles, amphibians, and fish (Table S6).

Notable trade of other elasmobranchs was uncovered during preliminary searches using non-English search terms. Dried angel shark skins (Squatiniformes: Squatinidae) were listed for sale on a Japanese website, with up to 70 angel shark derived products available for purchase, including five full skins ranging from US$132-188, three skins with removed fins worth US$133, lateral halves of skins, fins and skin sections. Additionally, 20 tails originating from Myliobatiformes (stingrays and their relatives) worth US$0.56-13.18 and two bowmouth guitarfish derived bracelets worth US$418.34 each were found on an Indonesian e-commerce site.

## 4 DISCUSSION

This study is the first we are aware of to focus on characterising trade of stingray leather, providing insights to an otherwise under-documented dimension of elasmobranch exploitation. By using low-cost, accessible survey methods, a minimum of 1247 stingray hides were identified for sale, with a realistic maximum > 5000, originating from individuals across their size range. Several hides seemingly derived from endangered species were identified, and East and Southeast Asia were highlighted as key regions involved in trade. By evaluating trends in patent filings and industry research, evidence for increasing commercial interest in the use of stingrays for their leather over the past ∼25 years is presented, corroborating existing reports (e.g. Clark-Shen et al., 2021; D’Alberto et al., 2022; Dent & Clarke, 2015; Muttaqin et al., 2024; Pauly et al., 2005). These trends are supported by reported dasyatid fishing pressures, centred in Southeast Asia, and CITES-listed batoid trade records. These results uncover clearly substantial trade of stingrays, 57% of which are threatened with extinction, for their leather, marketed as “luxury”, “exotic”, “eco-friendly”, “sustainable” and a “byproduct”. These claims are examined in context with the trade of other animal skins and management challenges are discussed.

### 4.1 Increased demand

While patent filings and publications are not a direct measure of the demands for wildlife products, alongside data sources such as landings, reported trade and online advertisements, they offer indications that commercial interest in stingray leather has increased. Patent filings increased during the 1920s and 1930s, directly related to increased interest on using elasmobranch skins by the Ocean Leather Company, and other individuals who developed tanning processes for the commercialisation of elasmobranch leathers (Castro, 2013). Interest in leather appears to drop off before resurging in the 2000s, with an increased number of patent filings and industry publications. Throughout the 1980s and 1990s, techniques were developed to process stingray skins to leather in Indonesia to increase fishers’ income, with reports that stingray leather was already available in Thailand (Ibrahim, 2003). Similarly, the popularity of stingray meat, especially from *Maculabatis* spp. took off in the 1980s (Clark-Shen et al., 2025). Since then, multiple industry and marketing publications suggest a continued interest in commercialising stingray leather to increase the value of stingray catch (e.g. Karthikeyan et al., 2009; Sahubawa et al., 2018; Sahubawa & Pertiwiningrum, 2020). Here, systematic searches revealed hides listed for sale as early as 2016 (Figure S5). However, Pauly et al. (2005) reported that stingray leather was advertised online over two decades ago. This demonstrates that internet-based markets have long played a role in the promotion and distribution of stingray leather, potentially leading to its popularity and intensifying population declines.

Landings data seems to suggest a dramatic increase in stingray landings after 2004, however, this is a manifestation of Indonesia’s switch to family-level reporting rather than a sudden increase in demand (Davidson et al., 2016). Overall reported batoid landings decreased after 2003 (Figure S4A). While improved management has compensated fishing pressures in some areas (Pacoureau et al., 2023), this decrease in batoid landings is also due to declining populations driven by overexploitation (Davidson et al., 2016). Furthermore, FAO landings data does not include IUU (illegal, unregulated and unreported) fishing and over half of landings are reported above the family level (Friedman et al., 2018). However, consistent levels of dasyatid landings have been reported since 2004, suggesting a consistent fishing pressure on stingrays, particularly in Southeast Asia. Additionally CITES trade data reveals continued trade of CITES-listed rays, particularly *Glaucostegus* and *Rhynchobatus* for their skins and leather.

### 4.2 Volume of trade

Despite limiting searches to only include full hides and not items (e.g. bags, wallets, and other accessories), the skins of at least 1247 individual stingrays which had been processed into leather were identified. Preliminary searches exposed seemingly extensive advertisements of additional stingray hides on social media sites and non-English e-commerce platforms, the scale of which could not be quantified. Previous studies have estimated substantial volumes of elasmobranch skin trade. Between 1997 and 2001, ray skins composed 4% of U.S. fish skin imports, averaging around 29,900 products per year, worth US$725,000 (Grey et al., 2006). D’Alberto et al. (2022), estimated ∼3000-4000 stingray skins were exported per month (36,000-48,000 per year) from Indonesia to the Philippines and Japan. Skins are one of the most internationally traded elasmobranch derivatives in Bangladesh, with an estimated 1210-2050 tonnes exported per year to China, Hong Kong, Myanmar, Singapore, and Vietnam, for both food and leather (Haque & Spaet, 2021). This suggests that true volumes of stingray leather trade could be much higher.

### 4.3 Implicated genera and regions

Most hides uncovered during systematic searches were unidentified dasyatids, of which 57% are threatened with extinction (see Figure 1). Here, direct evidence was found for the trade of species from the genera *Himantura*, *Maculabatis*, *Pateobatis* and *Urogymnus*. No hides were able to be identified as *Pastinachus* (see Methods), however, one seller mentioned the genus and previous studies have identified the genus involved in leather trade (D’Alberto et al., 2022; Pauly et al., 2005). Additionally, their distribution in the Indo-Pacific, maximum sizes and denticle bands align with the unspecified dasyatid hides of this study (Last et al., 2016b). Some large individuals from the genus *Brevitrygon* may be used, but, due to their small DWs, only for the smallest hides (Last et al., 2016b; 2023). From the five main genera (*Himantura*, *Maculabatis*, *Pastinachus, Pateobatis* and *Urogymnus*) over two thirds (69%) of species are currently threatened with extinction (Table S7). Additionally, *P. jenkinsii*, *U. asperrimus*, *M. gerrardi, M. macrura* and three out of four *Himantura* species are currently evaluated as Endangered (IUCN, 2025). The higher $ values of *H. uarnak* complex, *P. jenkinsii,* and *U. asperrimus* type hides may be driven their unique morphology, such as patterning and thorns, which may be more attractive to costumers, as well as lower catch rates (D’Alberto et al., 2022; Sahubawa & Pertiwiningrum, 2020; Sung & Fong, 2018; White & Dharmadi, 2007).

The origin of stingrays was listed by sellers as across Southeast Asia and East Asia. While some sellers reported that stingrays originated from Europe or North America, this is likely inaccurate as the distributions of suspected taxa involved are predominantly restricted to the Indo-West Pacific (Last et al., 2016b). Sellers were based globally; however, most hides were listed by sellers based in China. This could be a manifestation of the platforms included for searches, as Alibaba and AliExpress are focused on selling products from Chinese-based businesses. These trends in seller and origin locations suggest that stingrays originating primarily from East and Southeast Asia, are processed and sold onwards to sellers based in North America, China and Europe, which are then advertised on globally available e-commerce platforms.

### 4.4 Management challenges

Currently stingrays are not listed under any major international trade policies such as CITES, and thus background trade data of skins is not available for this family. Listing elasmobranchs on CITES has been shown to improve the management of sharks and rays, leading to certain countries implementing varying protections for different species (Acebes et al., 2026; Bond et al., 2025; Friedman et al., 2018). However, multiple challenges still exist. Currently 195 elasmobranch species are listed under CITES Appendix I and II, with many of these being added due to the look-alike clause, which lists similar-looking species (Table S8). While stingrays may benefit from being listed under CITES Appendix II (Clark-Shen et al., 2025), the family already consists at least 93 species, whose body plans are similar those of other families (e.g. neotropical stingrays, round rays, and stingarees). Therefore, listing stingrays could lead to over 100 additional elasmobranchs being added to CITES, potentially diverting attention from the most threatened species. As most stingrays used in the leather trade are listed as originating from Southeast and East Asia, and CITES regulations only directly apply to international trade, regional management approaches may be more suitable for these species, especially as some trade appears to be domestic (Muttaqin et al., 2024).

Stingray meat is an important food source in Southeast Asia, especially in Indonesia, where around 14% of the population has consumed elasmobranch meat, despite potential health risks (Abdullah et al., 2025; Nuruliawati et al., 2024). As the drivers behind wildlife trade are dynamic and complex, it is hard to assess whether the exploitation of stingrays is driven primarily by demands for their leather, meat or other products. While demands for leather may not be the underlying cause of fishing pressure, as skins of stingrays were originally discarded (Ibrahim 2003), increased interest in the product suggest that the market for stingray derived products has been growing, and the added value from skins has the potential to further incentivise exploitation, where it may not otherwise be economical. The most effective ways to curb trade likely involve research-based, collaborative efforts that tackle both supply and demand (Broad & Burgess, 2016; Thomas-Walters et al., 2020). Any trade regulations and management should be carefully applied across implicated taxa to ensure that exploitation does not shift to a different species (Clark-Shen et al., 2025).

Previous online surveys of e-commerce platforms and subsequent media attention have led to e-commerce platforms such as eBay and Etsy prohibiting the sale of certain wildlife products, such as bats (Coleman et al., 2024; Hunter et al., 2024). The overall effectiveness of these bans is unknown; however, one seller present on eBay and Etsy did advertise bat taxidermy alongside stingray leather, suggesting that enforcement of these bans is not effective (Table S6).

Additionally, sellers have continued to list illegal wildlife products, including rhino horns, turtles and elephant ivory, by using code words and emojis to avoid detection (Alfino & Roberts, 2020; Xu et al., 2020). Furthermore, sellers may shift their business to other platforms following the prohibition on one platform (Davies et al., 2022; Hunter et al., 2024). As sellers advertised their products across multiple e-commerce platforms, and some sellers have social media accounts or personal business websites as well as accounts on e-commerce platforms (pers. obs.), prohibiting the sale of products on one or two platforms may not help to decrease the online trade of stingray leather, and, instead, sellers may simply shift their business elsewhere, where trade is undocumented and unmonitored.

### 4.5 Evaluating sustainability claims

Stingray leather was sold alongside other exotic leathers and furs. While some of these products are CITES-listed (e.g. ostriches, crocodilians) due to concerns for their wild populations, a significant proportion of these animals are farmed (Green et al., 2023; Warwick et al., 2026). While the sustainability of other exotic leathers and the benefits of farming animals is debated, the trade of reptiles for their skin has, in general, been deemed sustainable due to their fast life histories and widespread cultivation (Colston et al., 2026). This, however, is not the case for stingrays, which take multiple years to reach maturity, only producing a few offspring, per reproduction cycle (e.g. Clark-Shen et al., 2025; Jacobsen & Bennet, 2011; White & Dharmadi, 2007). In opposition to how some sellers marketed hides, it would not be economically viable to farm large quantities of stingrays to produce leather (Grey et al., 2006). Marketing stingray leather as “sustainable” conflicts evidence that multiple endangered species were advertised for sale, and 57% of stingrays are threatened with extinction. This may mislead costumers into believing that stingray leather is produced from well-managed fisheries, or aquaculture, which is not necessarily the case.

### 4.6 Real-world applications

To aid researchers and authorities, stingray and other elasmobranch leather identification guides could be developed. This could be especially effective for identifying more distinct species, for example: *P. jenkinsii, U. asperrimus* and unbleached *Himantura* hides. Machine-learning approaches and software could be developed to help identify currently unidentifiable hides to higher resolutions, and potentially leather used in items, as has been conducted with shark fins (Barone et al., 2022; Carrillo-Aguilar et al., 2022). The harsh chemical processes involved during the tanning and bleaching of the skins may lead to DNA degradation, and therefore DNA testing to identify species may not be plausible. However, a promising pilot study by Hebenstreitova et al. (2024) has demonstrated that DNA could be amplified from tanned leopard skin, but further research into whether this would be possible with commercially available stingray hides should be conducted. Continued monitoring of e-commerce and other online platforms as well as physical market surveys could provide further insights into the true scope of the trade. The development and promotion of substitutes, whether synthetic, or derived from other animal leathers, could provide an alternative to stingray leather. However, the drivers behind a consumer’s interest in wildlife products is complex and efforts to change their behaviour could lead to unforeseen consequences (Thomas-Walters et al., 2020). Synthetic replacements to leopard fur have helped reduce the demand for poaching (Malgaonkar et al., 2026). However, stingray leather is widely marketed as “authentic”, “genuine” and “real” demonstrating the potential interest of consumers in real leather over artificial or faux alternatives. Increasing the awareness of the end-user to the threat-levels of stingrays and highlighting the potential sustainability of other “exotic” leathers could lead to shifting consumer trends.

These results provide a first snapshot into the current market for stingray leather, which, concerningly, appears to be increasing in size. This adds to current literature indicating that non-fin and non-meat derivatives are a key, but often overlooked, component of elasmobranch trade. Our findings offer further insight into the role of e-commerce platforms in facilitating wildlife exploitation, noting that legal trade may also be unsustainable. These low cost, desk-based research methods, which assess both current markets and past commercial interest, could be applied across taxa to further identify the commodification of other wildlife, demonstrating that manual searches of online markets can be used to unearth substantial quantities of trade, where other approaches are unfeasible.

## Ethics approval statement

The study methodology was approved by the Bangor University Ethics Committee (reference: 1480).

## Data accessibility statement

Data which supports the study findings are available upon reasonable request.

