## Supplementary Tables and Figures for "Unseen shagreen: Quantifying an emerging online trade in endangered stingray leather"

**Correspondence**: ingemturk@gmail.com

### SUPPLEMENTARY TABLES

**Table S1**: Potential taxa that can be identified by morphological characteristics remaining in stingray hides. A brief description of defining characteristics relevant to leather is included as are references to relevant species descriptions.

| Type of stingray leather | Description of leather outlining defining characteristics | References containing relevant species descriptions and images |
| --- | --- | --- |
| Dasyatidae unidentified | Mid-scapular thorn(s) often present. Denticle band varying in width. No distinguishing characteristics such as median rows of thorns or colouration (for unbleached and undyed hides). See Figure 2. | Last et al. (2016a; 2016b, pp. 522-618)<br>Manjaji (2004) |
| *Himantura uarnak* complex type (reticulate whipray) | Undyed and unbleached stingray hides covered with reticulations, ocelli, spots or rosettes. See Figure S6A. | Last et al. (2016b, pp. 561-564; 2016c)<br>Manjaji-Matsumoto & Last (2008) |
| *Maculabatis gerrardi/macrura* type (whitespotted/ sharpnose whipray) | Undyed and unbleached stingray leather, olive-brown coloured with white spots. See Figure S6B. | Last et al. (2016b, pp. 577 & 578)<br>Manjaji (2004, pp. 524-547) |
| *Pateobatis jenkinsii* type (Jenkins whipray) | Median row of thorns. Lacks parallel row of thorns on shoulder. Shape, size, and distribution of thorns unique amongst species with denticle bands. Denticle band narrow and often constricted around the gill arches. Hides often narrower than Dasyatidae unidentified and include skin from the tail. See Figure S6C. | Last et al. (2016a; 2016b, p. 602)<br>Manjaji (2004, pp. 548-559)<br>White et al. (2018 p. 254) |
| *Urogymnus asperrimus* type (porcupine ray) | Denticle band interspaced with large, sharp, tall thorns. Thorns extending all over the disk, beyond the denticle band. Thorns sometimes appear stellate when polished and sanded down for use in leather. See Figure S6D. | Last et al. (2016b, p. 615)<br>White et al. (2018, p. 266) |

**Table S2**: Relationships between disk width and denticle band width for various Dasyatidae spp. Denticle band widths were calculated from references related to interspiracular width where direct measurements were not mentioned in literature.

| Species | Denticle band as %DW | Comments | Reference |
|---|---|---|---|
| *Himantura australis* (Australian whipray) | 24% | Width at scapulocoracoid | Last et al. (2016c) |
| *Himantura leoparda* (leopard whipray) | 13.70% | From a 53cm DW individual. At scapular region. | Ogata & Murase (2023) |
| *Maculabatis ambigua* (Baraka’s whipray) | 27% | Width at scapulocoracoid | Last et al. (2016d) |
| *Maculabatis bineeshi* (short-tail whipray) | 37.6 – 38.4%<br>(mean: 38%) | Denticle band width at spiracle at least double interspiracular width. Interspiracular width: 18.8-19.2% DW | Manjaji-Matsumoto et al. (2016) |
| *Pateobatis jenkinsii* (Jenkins whipray) | 14.8-20.5%<br>(mean: 17.2%) | Denticle band width confined within interspiracular width.<br>Interspiracular width = 14.8-20.5% DW | Manjaji (2004, p. 5-54) |
| **Mean (*Himantura spp.)*** | **18.90%** | | |
| **Mean (all)** | **24.00%** | | |

**Table S3**: General linear model outputs related to the value and area of hides. Types of hide (raw and unpolished) are referenced against polished hides and patterned hides are referenced against un-patterned hides. “*” = significant at the 0.05 level.

| Model | Variable | estimate | SE | t-value | p-value |
|---|---|---|---|---|---|
| Value of Dasyatidae unidentified ~ Area * Type of hide (overall $p<0.0001$, adjusted $R^2=0.414$) | (intercept) | 30.05 | 3.4 | 8.83 | <0.0001* |
| | Area | 0.04 | 0.003 | 14.06 | <0.0001* |
| | Raw hides | 4.81 | 12.99 | 0.37 | 0.71 |
| | Unpolished hides | -16.69 | 4.83 | -3.46 | 0.0006* |
| | Area and raw hides | -0.01 | 0.01 | -0.8 | 0.42 |
| | Area and unpolished hides | 0.03 | 0.005 | 6.08 | <0.0001* |
| Value of unpolished Dasyatidae unidentified hides ~ Area * Pattern (overall $p<0.0001$, adjusted $R^2=0.414$) | (intercept) | 3.35 | 13.33 | 0.25 | 0.8 |
| | Area | 0.07 | 0.01 | 5.91 | <0.0001* |
| | Centre thorns | 7.02 | 13.98 | 0.5 | 0.62 |
| | Misc pattern | 22.78 | 16.08 | 1.42 | 0.16 |
| | Area and centre thorns | 0.01 | 0.01 | 0.89 | 0.37 |
| | Area and misc pattern | -0.003 | 0.01 | -0.25 | 0.8 |

**Table S4**: Terms used by sellers to describe stingray leather, the type of leather terms are used to describe and, where relevant, the origin and meaning of terms.

| Term used by sellers | Use case and meaning | Source |
| --- | --- | --- |
| Porcupine | Used by sellers to describe *U. asperrimus* type hides | This study |
| Tigerray, tiger shark, leopard stingray | Used by sellers to describe *H. uarnak* complex type hides | This study |
| Samegawa | Originates from the Japanese term for shark skin (鮫皮). Also called samekawa. Typically used to describe raw / uncoloured unpolished hides | This study |
| Shagreen | Used to describe leather deriving from sharks and rays.<br>Has also been used to describe horse leather and occasionally as a synonym for "rough" or "bumpy" surfaces.<br><br>Note: "crocodile shagreen" and "shagreen patch" are medical terms. | Guth (2015); Silverman (2016); this study. |
| Pearl fish skin, devil fish skin | Literal translations deriving from the Chinese common names for stingray skin - 珍珠魚皮 and 魔鬼鱼皮. Used to advertise stingray leather, typically from Chinese sellers. | This study |
| Galuchat | A French term popularised as a replacement for "chagrin" (French for shagreen), in the 1700s due to the popularity of Jean-Claude Galuchat's work with shagreen. | Guth (2015) |
| Raw, rawhide | Used by sellers to describe unpolished, uncoloured, sometimes bleached, (stingray) skins. | This study |
| Rowstone, row stone, row diamond, row, full spine, multispine, spine or male stingray | Used by sellers to describe *P. jenkinsii* type hides. | This study |
| Pearl, tiger eye, emperor nodes, jewel-crown | Used by sellers to describe the mid-shoulder denticles of stingrays. | This study |

| | | |
|---|---|---|
| Rayskin | Skins deriving from rays. Typically unpolished and uncoloured. | This study |
| Fish skin/leather | Used alongside other terms to describe stingray leather, also used to describe other fish leathers. | This study |

**Table S5**: Terms used by sellers in stingray leather product listings.

| Terms | Number of sellers | % of sellers | Number of hides | % of hides |
|---|---|---|---|---|
| **Source and sustainability** | | | | |
| Farmed | 2 | 5.13% | 19 | 1.52% |
| Wild | 2 | 5.13% | 30 | 2.40% |
| Eco-friendly, sustainable, maintaining long-term survival | 4 | 10.26% | 90 | 7.21% |
| Not from a protected species | 1 | 2.56% | 35 | 2.80% |
| Byproduct of the meat industry | 3 | 7.69% | 85 | 6.81% |
| Not on the US Endangered Species List | 1 | 2.56% | 5 | 0.40% |
| **CITES / permit mentions** | | | | |
| Not CITES restricted, doesn't require permits, seller ensures they meet CITES regulations | 5 | 12.82% | 85 | 6.81% |
| **Cultural references** | | | | |
| Historically used | 2 | 5.13% | 49 | 3.93% |
| Ceremonial | 1 | 2.56% | 3 | 0.24% |
| Traditional in Japan, used for Japanese swords and katanas | 5 | 12.82% | 5 | 0.40% |
| **Other** | | | | |
| Genuine, authentic, real, natural, native | 32 | 82.05% | 1082 | 86.70% |
| Luxury, luxurious | 9 | 23.08% | 248 | 19.87% |
| Exotic, unique, rare, distinctive, one of a kind | 20 | 51.28% | 288 | 23.08% |

**Table S6**: Non-elasmobranch wildlife products advertised by sellers. Common names are those used by sellers.

| **Wildlife product** | | **Number of sellers** |
|---|---|---|
| **Amphibians** | Bullfrog leather | 3 |
| | Cane toad leather | 1 |
| **Birds** | Eagle claw | 1 |
| | Ostrich feathers | 1 |
| | Ostrich leather (from the leg, body, neck) | 20 |
| | Pheasant feathers | 1 |
| **Fish** | Fish skin/leather (Abalistes) | 1 |
| | Fish skin/leather (Arapaima) | 6 |
| | Fish skin/leather (Arowana) | 1 |
| | Fish skin/leather (Carp) | 2 |
| | Fish skin/leather (Cod) | 1 |
| | Fish skin/leather (Eel) | 4 |
| | Fish skin/leather (Perch) | 1 |
| | Fish skin/leather (Salmon) | 6 |
| | Fish skin/leather (Tilapia) | 4 |
| **Mammals** | Badger claw | 1 |
| | Bat taxidermy | 1 |
| | Beaver tail leather | 4 |
| | Beaver tooth | 1 |
| | Camel leather | 2 |
| | Coyote tooth and fur | 1 |
| | Elephant ear leather | 1 |
| | Fox fur/tail/head | 4 |
| | Fox tooth | 1 |
| | Goat skin/fur | 11 |
| | Kangaroo leather | 3 |
| | Kudu horn | 1 |
| | Mink fur/head/tail | 2 |
| | Moose tooth | 1 |
| | Oryx horn | 1 |
| | Porcupine quill | 1 |
| | Rabbit fur | 6 |
| | Raccoon fur/tail | 2 |
| | Reindeer antler | 1 |
| | Reindeer fur | 1 |
| | Skunk fur | 1 |
| | Springbok hide/horn | 2 |
| | Squirrel skin | 1 |
| | Wolf claw | 1 |

| | | |
| --- | --- | ---: |
| | Zebra skin/leather | 2 |
| **Reptiles** | Alligator leather | 9 |
| | Caiman leather | 4 |
| | Crocodile leather | 9 |
| | Lizard leather (iguana) | 3 |
| | Lizard leather (ring) | 4 |
| | Lizard leather (teju) | 5 |
| | Lizard leather (unspecified) | 12 |
| | Reptile leather (unspecified) | 1 |
| | Snake skin/leather (anaconda) | 4 |
| | Snake skin/leather (cobra) | 4 |
| | Snake skin/leather (diamondback snake) | 1 |
| | Snake skin/leather (Indonesian water snake) | 1 |
| | Snake skin/leather (karung snake) | 3 |
| | Snake skin/leather (mangrove snake) | 1 |
| | Snake skin/leather (python) | 8 |
| | Snake skin/leather (rattlesnake) | 3 |
| | Snake skin/leather (sea snake) | 2 |
| | Snake skin/leather (unspecified) | 8 |
| | Snake skin/leather (water snake) | 2 |
| | Snake skin/leather (whipsnake) | 1 |
| | Turtle shell | 1 |

**Table S7**: IUCN Red List of Threatened Species threat category for genera potentially involved in the trade of stingray leather, due to their morphologies, distributions and size. Genera included: *Himantura, Maculabatis, Pateobatis, Pastinachus* and *Urogymnus.* ”CR” = Critically Endangered, “EN” = Endangered, “VU” = Vulnerable. Data from IUCN (2025)

| **Threat category** | **Number of species** |
| --- | --- |
| Critically Endangered | 3 |
| Endangered | 15 |
| Vulnerable | 2 |
| Near Threatened | 4 |
| Least Concern | 4 |
| Data Deficient | 1 |
| **Total number of species** | **29** |
| **Total number threatened (CR, EN, VU)** | **20 (69%)** |

**Table S8**: Elasmobranch families containing at least one species listed on the Convention on International Trade in Endangered Species of Wild Fauna and Flora (CITES) Appendices. “x” represents presence in an Appendix.

| Family | Appendix I | Appendix II | Appendix III |
| --- | --- | --- | --- |
| Alopiidae (Thresher sharks) | | x | |
| Carcharhinidae (Requiem sharks) | x | x | |
| Centrophoridae (Gulper sharks) | | x (enters into effect June 2027) | |
| Cetorhinidae (Basking sharks) | | x | |
| Glaucostegidae (Giant guitarfishes) | | x | |
| Lamnidae (Mackerel sharks) | | x | |
| Mobulidae (Devil rays) | x | | |
| Potamotrygonidae (Neotropical stingrays) | | x | x (Brazil, Columbia) |
| Pristidae (Sawfishes) | x | | |
| Rhincodontidae (Whale sharks) | x | | |
| Rhinidae (Wedgefishes) | | x | |
| Rhinobatidae (Guitarfishes) | | x | |
| Sphyrnidae (Hammerhead sharks) | | x | |
| Trikidae (Hound sharks) | | x (enters into effect June 2027) | |

### SUPPLEMENTARY FIGURES

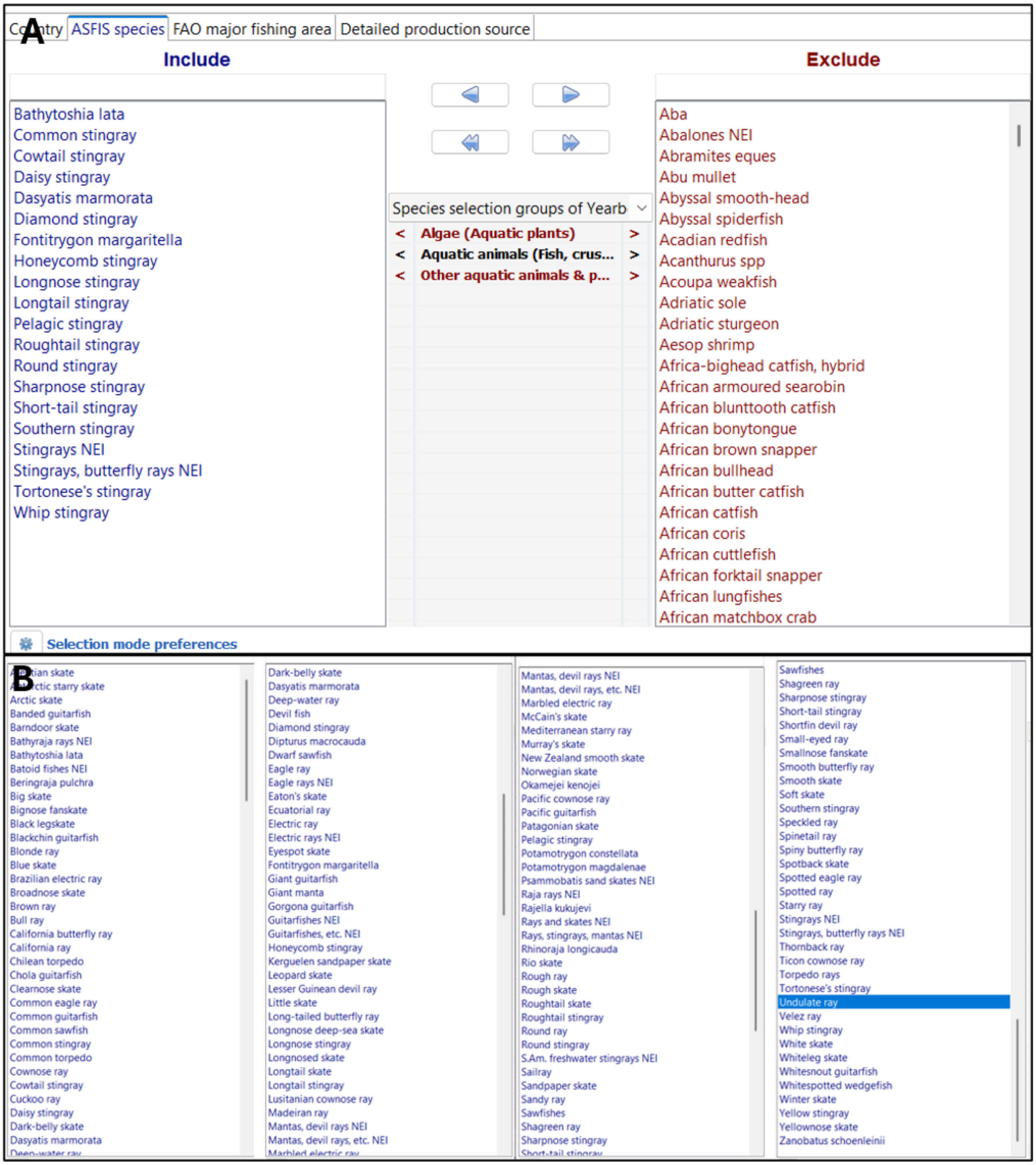


**Figure S1**: ASFIS species categories selected from FishStatJ (FAO, 2026) to represent A) the family Dasyatidae (stingrays) and B) all batoids (rays and skates)

### Search Selection:

| | |
|---|---|
| Year Range | **From**: 1975<br>**To**: 2024 |
| Exporters | All countries & territories |
| Importers | All countries & territories |
| Sources | All sources |
| Purposes | All purposes |
| Trade Terms | SKI - skins,SKP - skin pieces,SKS - skin scraps,LEA - leather,LPL - leather products (large),LPS - leather products (small),SKO - leather items |
| Species | Elasmobranchii |

**Figure S2**: Selections included to select skin and leather related trade of CITES-listed batoids. Non-batoid elasmobranchs were removed after comparative tabulation data was downloaded.

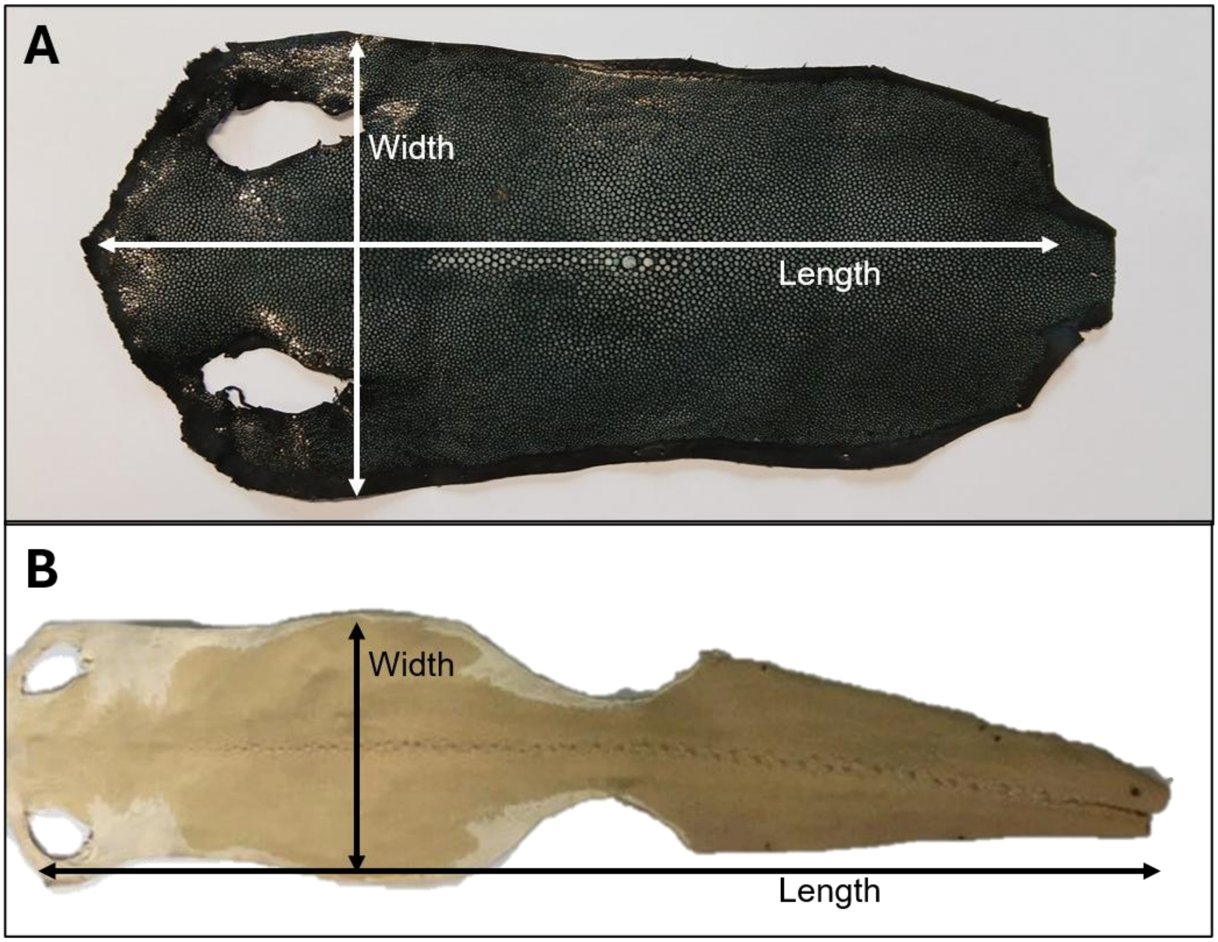


**Figure S3**: Length and width measurements taken from stingray hides available for sale. A) polished Dasyatidae unidentified type, B) unpolished and undyed *Pateobatis jenkinsii* type.

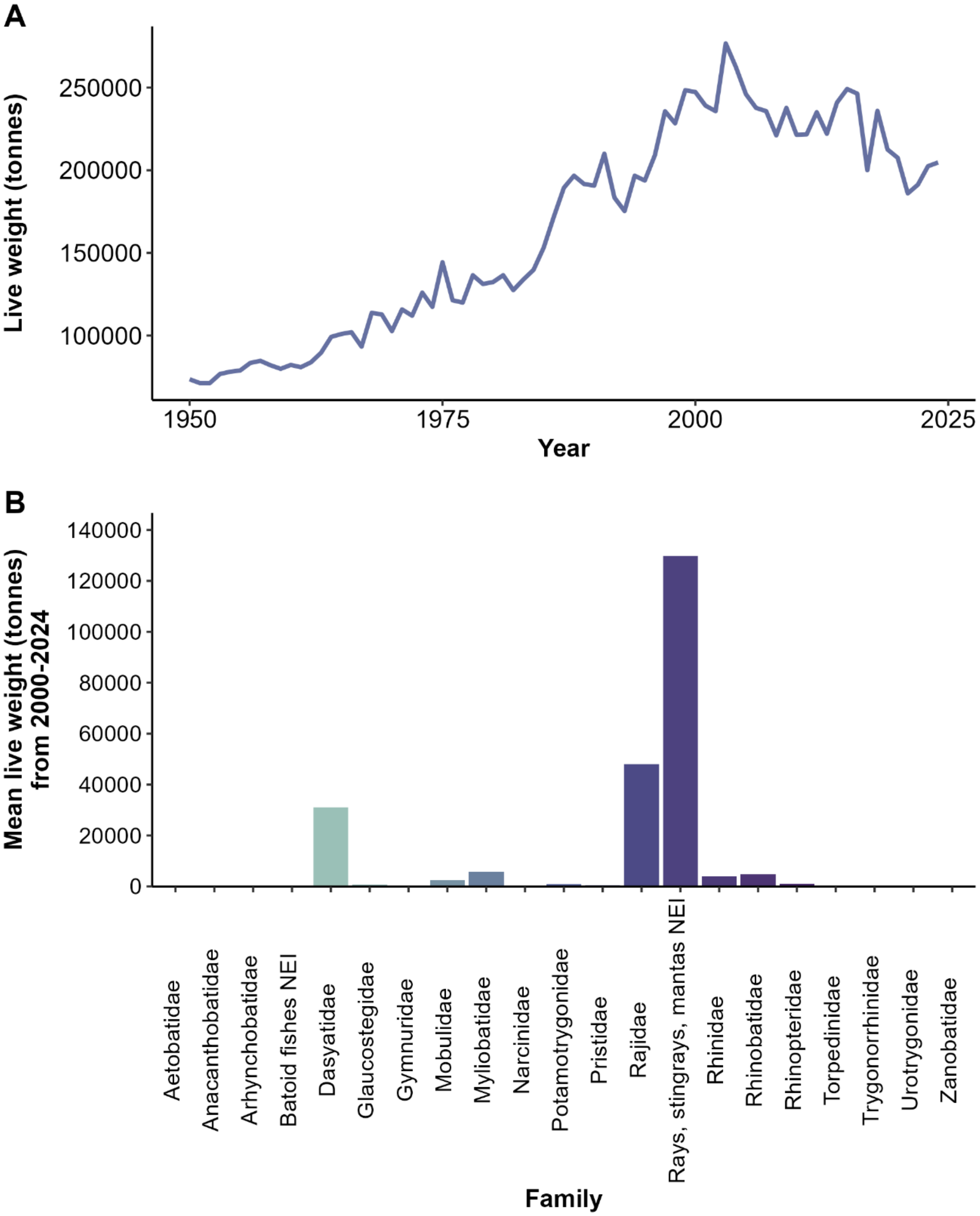


**Figure S4**: Trends in reported overall batoid (skate and ray) landings. A) Live weight (tonnes) of batoid landings between 1950 and 2024, B) Mean live weight of batoid landings per family, or lower resolution category, averaged between 2000-2024, during years where landings were recorded as >0 tonnes. “NEI” = “Not elsewhere included”. Data from FAO (2026).

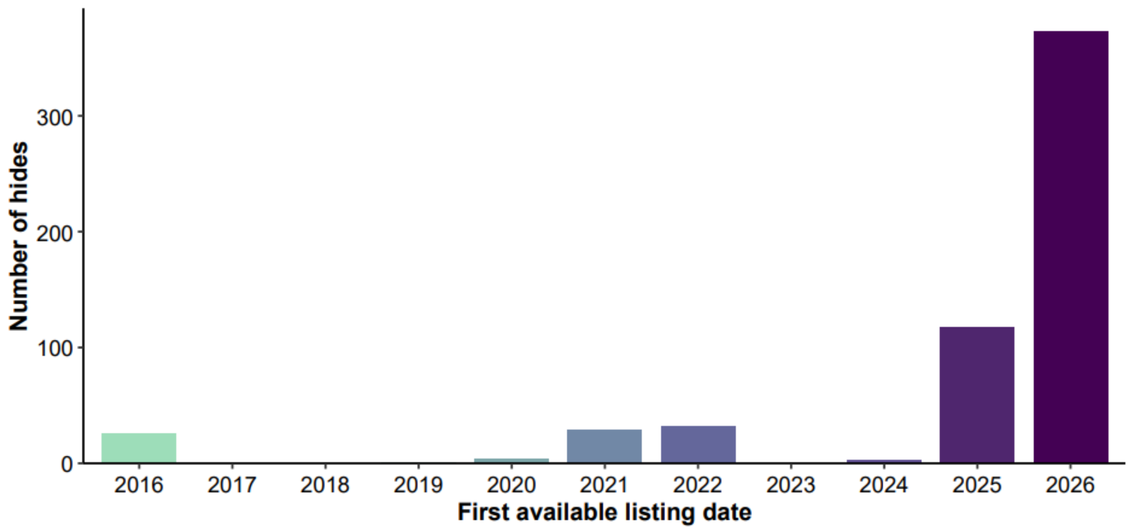


**Figure S5**: First listing date available for advertised hides. Note: some e-commerce platforms un-list sold items, other platforms update listing dates each time the listing is updated by the seller, or when an item is sold. Not all listings provided a listing date.

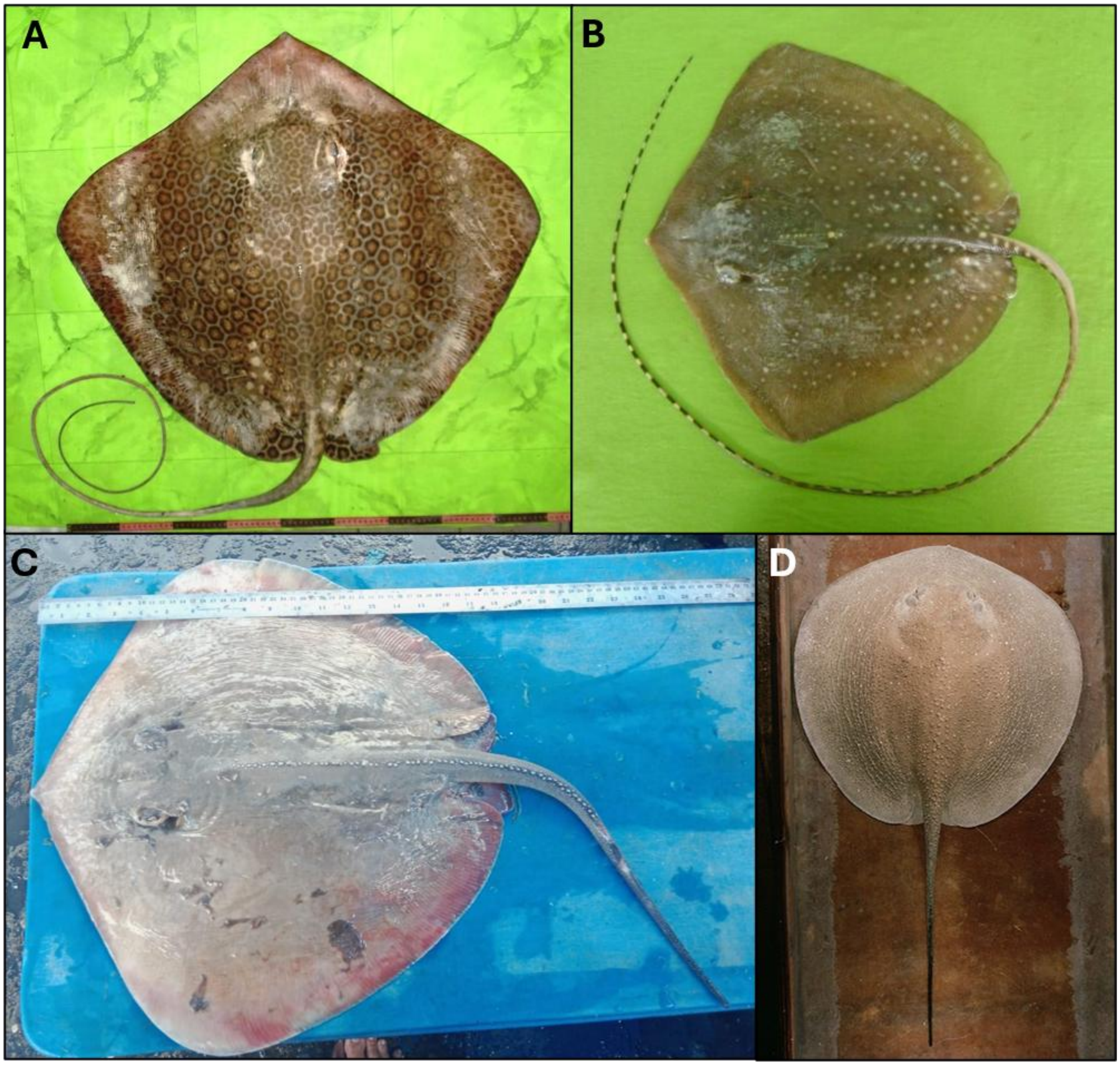


**Figure S6**: Species/genera potentially identified from stingray hides. A) *Himantura leoparda* (leopard whipray)*,* 90cm disk width (DW), Karachi, Pakistan; B) *Maculabatis gerrardi* (whitespotted whipray), 34cm DW, Karachi, Pakistan; C) *Pateobatis jenkinsii* (Jenkins whipray), 50cm DW, West Sumatra; D) *Urogymnus asperrimus* (porcupine ray), Marshall Islands. Credit: A) H. B. Osmany (2014); B) H. B. Osmany (2008); C) S. Ainsyah (2026); D) J. E. Randall (1981), CC-BY-NC 4.0
